# An iron oxide nanoparticle reprograms a macrophage through a particle program that iron amplifies

**DOI:** 10.64898/2026.12.07.772084

**Authors:** Lifeng Yin, Chunlian Zhong, Weiya Chen, Michelle Weng, Jerry Gao, Charles Wang, Zhaoqing Cong

## Abstract

Ferumoxytol and related iron oxide nanoparticles are reported to polarize macrophages toward a pro-inflammatory state, a claim now used to justify repurposing an approved iron supplement as a cancer immunoadjuvant. The claim rests on panels of three or four genes measured by quantitative PCR. We asked what survives when those gene names are tested against every public transcriptome in which macrophages meet iron, under a pre-specified exposure control that requires each contrast to prove iron reached the cell before its result is read. A screen of GEO and ArrayExpress returned 134 candidate series; seven contrasts clear the gate. No ferumoxytol-treated macrophage transcriptome has been deposited, so what is testable is iron loading of macrophages by the agents that are in the public record, and the gene names rather than the formulation are what carry over. Iron oxide is not inert. In primary mouse bone-marrow macrophages, 25 ug/mL of a 13 nm SPIO moves 5,023 genes and suppresses the ISGF3 interferon module by 24.1% of the LPS anchor at a random-set z of -8.57, where the literature reports type I interferon induction. The polarization panels are only half recovered, and the one gene that moves in an iron-specific way does so 1.19-fold. Most of the response is shared with iron-free silica (Spearman rho 0.647 across 5,203 genes) with iron scaling it 2.44-fold. Two further comparisons bound the effect. Soluble heme in the same cell lineage averages +0.9% across three timepoints, but that average hides a biphasic course: the module rises at 6 h (+33.2%) and falls at 24 h (-14.2%) and 72 h (-16.3%), so soluble iron also suppresses it, at 59% of the particle’s depth at the matched timepoint. The particle deepens a suppression that iron alone can reach in part, and the suppression holds on two further interferon sets while the induction does not. Amorphous silica reproduces it dose-dependently in an independent dataset on the same platform (-4.9% to -13.6% over six contrasts), while single-walled carbon nanotubes move the same module +58.9% in human macrophages, so it is also not a property of particulate exposure in general. What the published claims describe is closest to what soluble iron does: both soluble forms recover three of the four ferumoxytol genes, the particle recovers two, and one of those two also falls, by half as much, under iron-free silica.

## 1 Introduction

Zanganeh and colleagues reported in 2016 that ferumoxytol, an iron supplement approved for iron-deficiency anemia (1) and used off label as a magnetic resonance imaging contrast agent (2), inhibits tumor growth (3) by driving macrophages toward a pro-inflammatory phenotype (4). The transcriptional evidence was four genes by quantitative PCR in macrophages recovered from transwell co-culture with MMTV-PyMT carcinoma cells: *Tnf* and *Cd86* up, *Mrc1* and *Il10* down. An earlier report of SPION shifting THP-1-derived M2 macrophages toward an M1-like state is cited in its support (5). Korangath and colleagues extended the argument in 2024 (6), reporting that a starch-coated iron oxide nanoparticle activates TLR3 signaling through TRIF and IRF3 to produce a type I interferon response, with *Nos2* and *Tnf* induced and *Arg1* suppressed in RAW264.7 cells. Iron handling and macrophage phenotype are coupled in both directions. Polarization alone changes expression of the iron storage and export genes (7, 8), and iron loading has been reported to give tumor-associated macrophages antitumor activity (9).

Both papers are read as showing that iron loading instructs macrophage fate. That reading supports dosing patients with an approved iron supplement for an immunological purpose, and it underwrites a design logic in which iron is the active ingredient of a nanoparticle therapeutic.

Two features of the evidence invite a check. The transcriptional claims rest on three or four genes, not on transcriptomes. And in both experiments the macrophages sat in an inflammatory context, co-cultured with cancer cells in the first case and in LPS plus interferon-gamma medium for the stronger effect in the second, so iron was never the only thing that differed.

Network analysis of human macrophage activation places the M1 and M2 labels at the ends of a spectrum of at least nine programs (10), and a pair of markers taken from those ends carries little of that structure (11).

A three-arm magnetomechanical experiment gave us a reason to look harder. Separating the particle from the rotating field that drives it, iron loading alone produced zero genes at FDR < 0.05 while the field produced over a thousand. That is one dataset, one module definition and one dose. This study asks whether the observation generalizes, and whether the specific gene names on which the published claims rest are recovered when iron is the only variable.

One limit shapes everything that follows. No ferumoxytol-treated macrophage transcriptome has been deposited in GEO, and the single ferumoxytol series in the whole screen profiles hematopoietic stem cells. What can be tested is therefore not ferumoxytol but the claim’s transferable part: whether loading a macrophage with iron, by the agents that are in the public record, moves the gene names the claim rests on. Where a result turns on the specific material, we say which material it was.

We wrote the decision rule before looking. The criteria, gene panels, directions, admissibility thresholds and the conditions under which the project would be abandoned were fixed in a document dated before any expression matrix was downloaded (12).

## 2 Methods

### 2.1 Screen

We searched GEO (13) through E-utilities and ArrayExpress through BioStudies (14) in thirteen query families covering nanoparticulate iron, soluble iron and myeloid terms. Series-level text search under-recovers this literature: "iron oxide" with "macrophage" returns five series at series level and 181 at sample level, because treatment agents are recorded in GSM titles and characteristics and rarely in the series summary. All queries were therefore run at sample level and rolled up to parent series (Supplementary Tables S1 to S3).

134 series were triaged into five tiers by how directly they bear on the claim (Figure 1A). They came out of 260 unique series that entered a keyword pre-screen, of which 131 passed, with three more recovered through ArrayExpress after the GEO term list failed to match them (Figure 1B). A second, separate screen for non-iron engineered nanomaterials in myeloid cells returned 50 series, of which three carry scorable particle-versus-control contrasts in macrophages.

**Figure 1.**
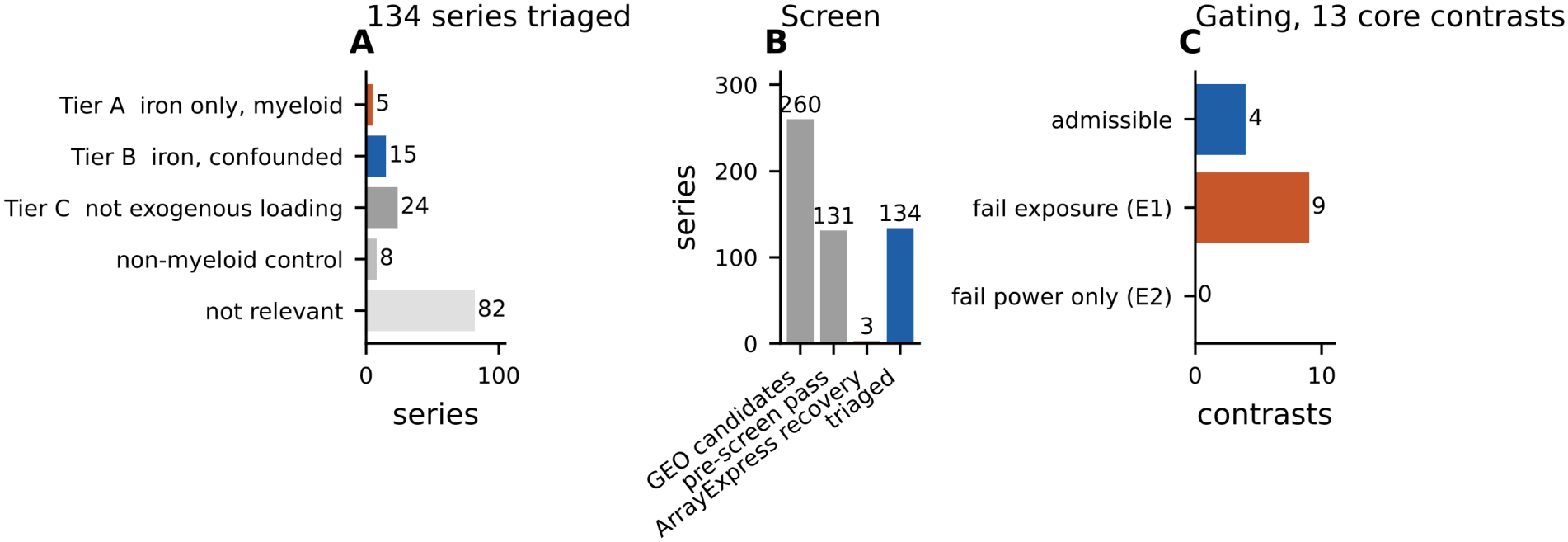
The corpus. **(A)** Triage of the 134 screened series. **(B)** Attrition of the series-level screen, including three series the GEO queries missed and ArrayExpress recovered. **(C)** Why contrasts drop out, over the thirteen pre-specified core contrasts: nine fail the exposure gate (E1) and none fails the power gate alone.

### 2.2 Gene panels

**Panel Z1** is the Zanganeh claim: *Tnf* up, *Cd86* up, *Mrc1* down, *Il10* down. **Panel Z2** is the Korangath in vitro claim: *Nos2* up, *Tnf* up, *Arg1* down. **Panel Z3** is the Korangath pathway claim, read as *Ticam1*, *Tlr3*, *Irf3*, *Ifnb1* plus the ISGF3-specific module of Platanitis et al. (15), 118 genes in mouse and 82 in human, a defined subset of the interferon-stimulated genes (16) (Supplementary Table S18).

**Panel E** is an exposure control: *Fth1*, *Ftl1*, *Slc40a1* and *Hmox1* up, *Tfrc* and *Ncoa4* down. These are IRP/IRE-governed (17, 18) or heme-oxygenase (19) readouts of the labile cytosolic pool. *Fth1* and *Ftl1* report ferritin iron storage (20), *Slc40a1* the hepcidin-regulated exporter (21), and *Ncoa4* ferritinophagy (22). They report that iron reached the cell, independently of any polarization program. Panel E is a gate, not a result: a dataset in which iron never reached the cytosol returns no transcriptional change for a reason unrelated to the biology under test, and reading that as a null is an error.

### 2.3 Admissibility

A contrast is admissible only if it satisfies both of:

**E1**, at least three of six Panel E genes move in the loading direction at nominal p < 0.05, or the Panel E module z against 1,000 size-matched random gene sets exceeds +2;

**E2**, at least 100 genes at FDR < 0.05 anywhere in the transcriptome.

A contrast failing either is reported as not assessed and never counts as a null. Where a platform lacks a panel gene the denominator is reduced and stated (Supplementary Tables S4 to S7).

### 2.4 Scoring

Module scores use singscore (23) on the unfiltered matrix with a null of 1,000 size-matched random gene sets, reported as z. Differential expression uses limma (24) for arrays and DESeq2 (25) for counts on a detection-filtered matrix, where the filter is `rowSums(x > 0) >= max(2, floor(0.25 n))` and n counts the samples in that contrast rather than the series. Benjamini-Hochberg (26) at FDR < 0.05.

Panel recovery follows the pre-specified rule: a gene counts as recovered when it moves in the published direction at **nominal** p < 0.05, and a panel counts as recovered when at least three of its genes do so at a one-sided exact binomial p < 0.05 against a null hit rate of 0.025. The binomial condition is satisfied by every panel reaching the three-gene threshold in this corpus, so no verdict turns on it. Figures mark both that threshold and the stricter FDR < 0.05, because the two diverge in the smallest series.

Module shifts are expressed against an LPS chemical anchor, 0.12455 in mouse and 0.10017 in human. These percentages are not interchangeable with those of the earlier study, which used a differently reconstructed anchor for part of its analysis. The scoring library reproduces that study’s archived results to five decimal places on module shifts and exactly on gene counts.

Replicate structure is carried into the design where the deposited data provide it: the six GSE261778 organ contrasts and the sorted-fraction contrast are stratified by organ, the GSE46983 heme contrast by timepoint (and, because it carries a single array per arm at each of its three timepoints, also reported per timepoint in Section 3.7), and the GSE110947 hemin contrast by donor. One dataset is single-cell (GSE275018); its 18,244 myeloid cells were pseudobulked per sample before scoring (27), so every contrast in this work is a sample-level comparison.

### 2.5 Second-axis analysis

Three quantities in Section 3.5 compare the iron and the particle arm of GSE44294 gene by gene, over the 5,203 genes significant at FDR < 0.05 in either arm.

Shared-program correlation is Spearman’s rho between the two arms’ log2 fold changes over that gene set, with a pre-specified threshold of 0.5 above which the response is called generic to particles rather than specific to iron.

Amplitude ratio is the root mean square log2 fold change of the iron arm divided by that of the particle-only arm over the same gene set, and the regression slope is the ordinary least-squares slope of the iron arm on the particle-only arm through the same points.

The iron-specific residual is that regression’s residual: for each gene, its observed iron-arm log2 fold change minus the value the particle-only arm predicts for it. Residuals carry no test of their own, so a panel gene counts as recovered on the residual when its residual moves in the published direction and its raw iron-arm contrast reached nominal p < 0.05. Module means are taken over the module genes present in the gene set. This asks what iron does beyond scaling the particle response. The residual mean of a module is reported against the genome-wide residual mean of zero that least squares imposes.

Software: singscore 1.26.0 on R 4.4.3, limma 3.62.1, DESeq2 1.46.0.

Two further checks accompany every admissible contrast. Each module shift carries a 95% interval from 2,000 resamples of the module’s own gene list, drawn with replacement and deduplicated because a set-based score is insensitive to repeated members, so each resample scores a random subset averaging 63% of the module. The interval is correspondingly conservative. It is the uncertainty that matters for a score defined by a gene set, and it does not cover sampling variation across replicates. And each contrast is rescored on two gene sets derived independently of ISGF3 occupancy, the Hallmark interferon-alpha and interferon-gamma response sets (28), so that no conclusion rests on one module definition. For contrasts that fail the gate, the minimum effect that would have cleared |z| = 2 against size-matched random sets is reported, which separates an effect that was absent from one that was unmeasurable.

## 3 Results

### 3.1 Most of the literature cannot be assessed

Of thirteen pre-specified contrasts in the three load-bearing datasets, four are admissible and only two of those are iron exposures (Figure 2). The nine that drop out fail at the exposure gate rather than for want of power (Figure 1C).

**Figure 2.**
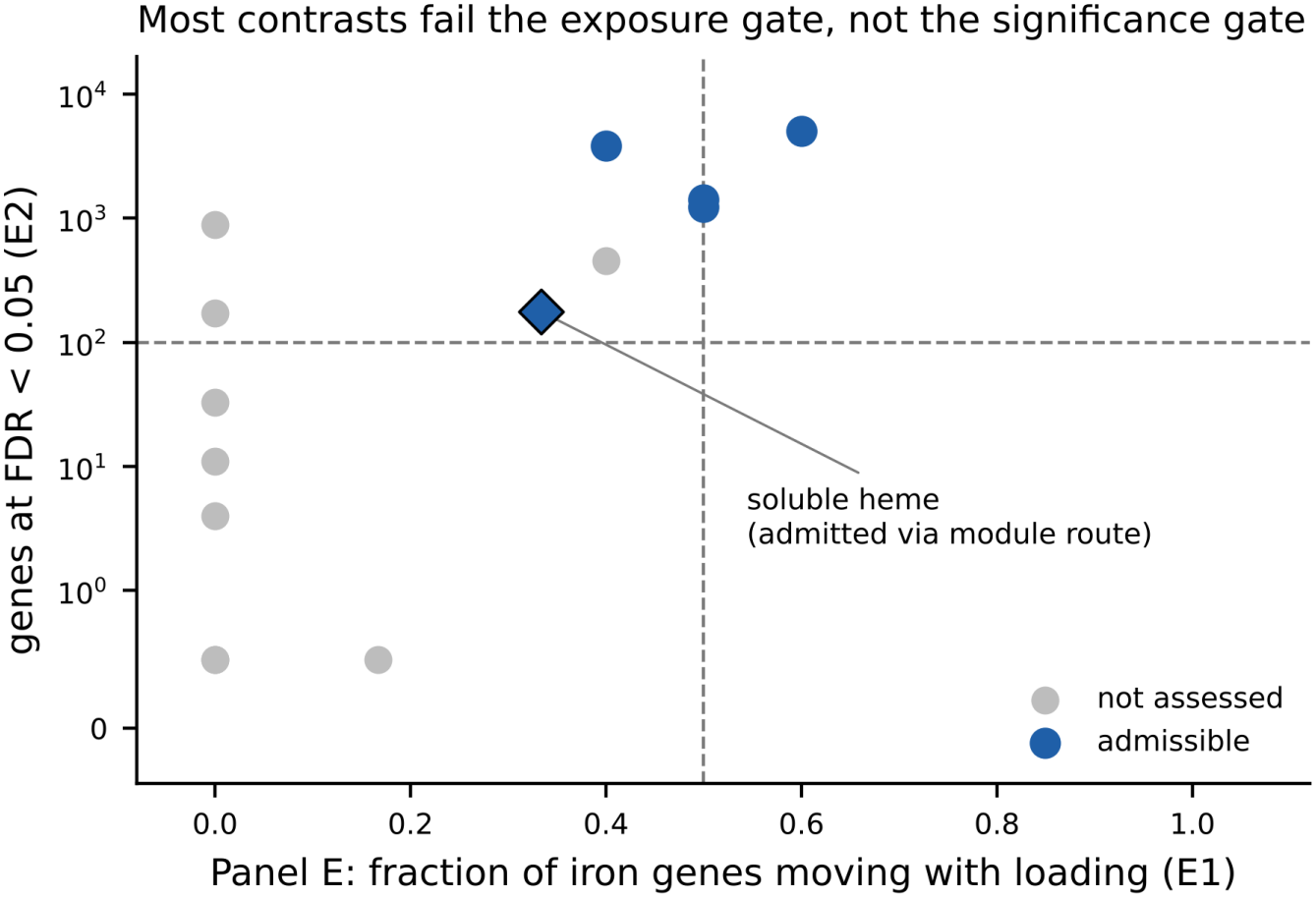
The admissibility gate. Thirteen points are the pre-specified core contrasts and the diamond is the soluble heme contrast. Horizontal axis, the fraction of Panel E genes moving in the loading direction at nominal p < 0.05 (E1, threshold 0.5); vertical axis, genes at FDR < 0.05 (E2, threshold 100) on a log scale with zero at the floor. The heme contrast and the SPIO plus LPS contrast (Panel E module z = 4.11) enter through the module route and therefore sit left of the gene-route threshold.

The dataset we expected to carry the study fails. Korangath’s in vivo RNA-seq (GSE261778) delivers 5 mg Fe per mouse intravenously and profiles six organs at day 7 against PBS controls. Panel E returns **zero** hits in all six, and five of six fall below 100 differentially expressed genes: bone marrow 4, lymph node 11, liver 33, lung 0, spleen 0, tumor 173.

Dilution is the obvious objection, since iron-laden myeloid cells are a minority of a whole organ. The dataset answers it. It also contains magnetically sorted particle-associated cells, and contrasting those against whole tissue within the treated arm, stratified by organ across bone marrow, liver, spleen and tumor, gives **7,285 genes at FDR < 0.05**. Panel E still returns 2 of 6, and the two genes that report iron handling most directly point the wrong way: *Slc40a1* at -0.977 (FDR 2.0e-4) where loading predicts up, and *Tfrc* at +0.603 (FDR 0.058) where loading predicts down. *Hmox1* does rise (+0.684, FDR 0.044), but heme oxygenase reports oxidative stress as readily as iron (19). A 7,285-gene separation with ferroportin down and transferrin receptor up is a different cell population, not an iron-loaded one. Magnetic sorting enriches phagocytes, and that is what the contrast measures.

The pre-specified condition under which this study would have been abandoned required GSE261778 to recover Panel Z3 with Panel E confirming exposure. Panel E does not confirm exposure, so the condition cannot fire and the published mechanism cannot be tested on the data deposited to support it. We recorded this before computing any Panel Z value.

The iron-only arm of the magnetomechanical experiment is also not assessable: Panel E 1 of 6, zero differentially expressed genes. Its zero is method-independent, returned by limma and by DESeq2 alike, but zero genes is a statement about power, and the pre-specification refuses to read it as absence.

### 3.2 The exposure control separates iron from particle

One experiment carries the in-vitro comparison. GSE44294 (29) exposed mouse primary bone-marrow macrophages to SPIO or amorphous silica at 25 ug/mL for 24 h, three replicates per arm, after which the particles were washed out and the cells held a further 4 h in fresh medium with or without an LPS challenge, on one platform. The primary publication reports a 13 nm primary diameter for the SPIO and 50 nm for the silica; in water the SPIO agglomerates to 453 nm against 87 nm for silica, and in serum-containing medium its hydrodynamic diameter falls to 274 nm (29). Agglomeration state and the adsorbed protein layer set the dose a cell actually receives (30, 31), and the source study addressed this directly: sedimentation dosimetry put the delivered dose of the two particles at similar levels, and confocal imaging confirmed silica uptake (29). This is a laboratory preparation, not a clinical formulation, and it is not ferumoxytol.

Panel E behaves as a control should (Figure 3; Supplementary Table S8):

**Figure 3.**
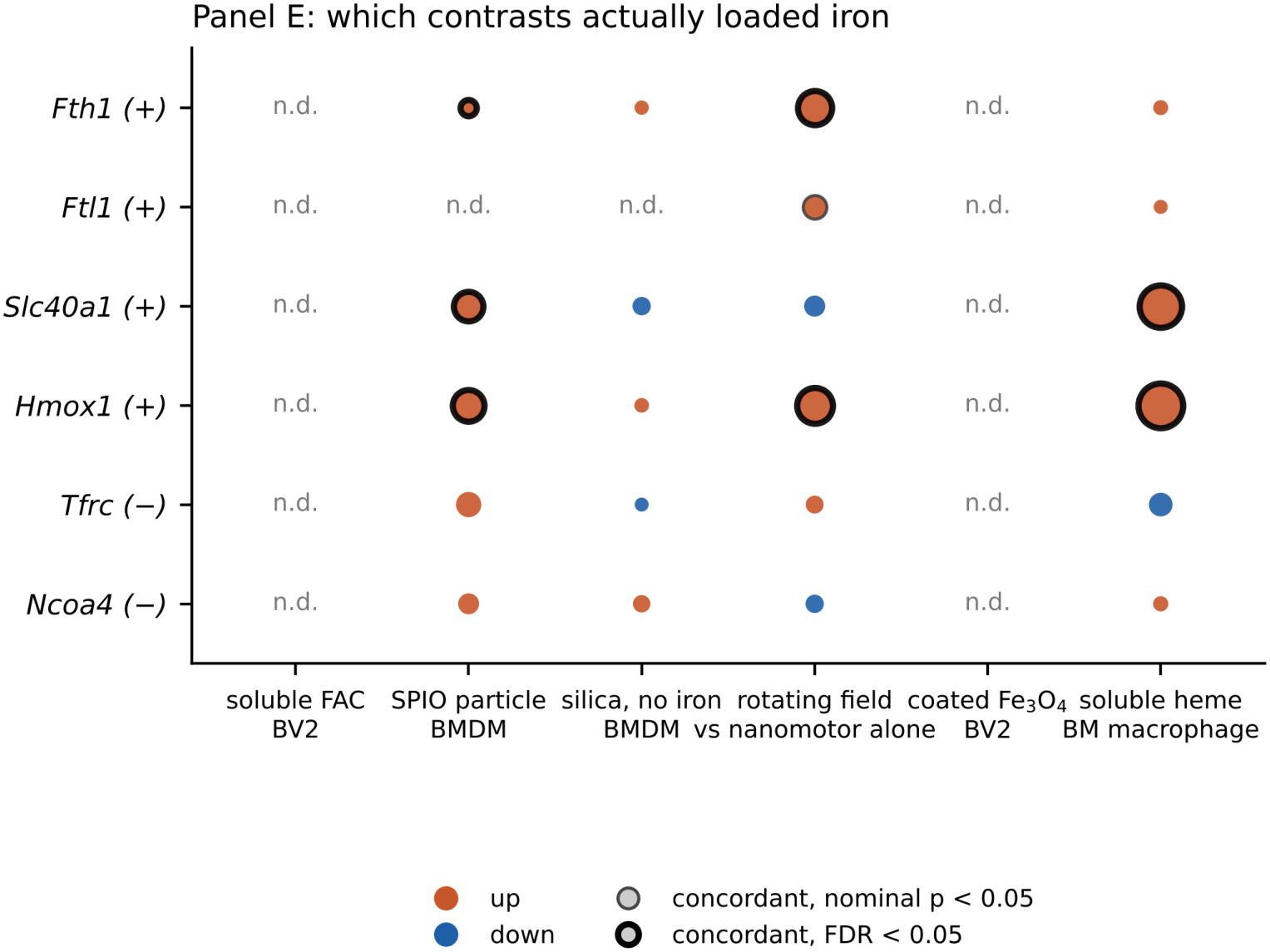
Exposure control. Panel E genes across the six scored iron and particle contrasts. Symbol area is the absolute log2 fold change and color is direction. A thin outline marks a gene moving in the expected direction at nominal p < 0.05; a heavy outline marks one that also clears FDR < 0.05. The bracket after each gene gives the direction expected under iron loading, and n.d. marks a gene absent from that platform (shown as n.d. or left empty).

| **Gene** | **Expected** | **SPIO vs control** | **Silica vs control** |
|---|---|---|---|
| *Hmox1* | up | **+1.161** (FDR 2.7e-11) | +0.032 (0.82) |
| *Slc40a1* | up | **+0.973** (3.0e-12) | -0.208 (0.029) |
| *Fth1* | up | **+0.101** (1.1e-3) | +0.018 (0.72) |
| *Tfrc* | down | **+0.640** (5.0e-10) | -0.003 (0.98) |
| *Ncoa4* | down | **+0.354** (4.0e-7) | +0.160 (0.021) |

Bold marks FDR < 0.05 in either direction. Recovery under the pre-specified rule additionally requires the expected direction at nominal p < 0.05, which Figure 3 marks.

Silica produces 886 differentially expressed genes and no iron-handling response. SPIO produces 5,023 and a strong one. These counts exceed the 67 and 1,029 reported by the primary publication because its criteria required a 1.5-fold change in addition to FDR < 0.05, while the pre-specified rule here uses FDR alone (29). The panel reads iron rather than particles. Two genes move against expectation in the iron arm, both IRP/IRE readouts. E1 was pre-specified as three of six rather than unanimity, so the gate absorbs them.

### 3.3 Iron oxide half-recovers the published claim, and the half it recovers is not iron-specific

On the clean iron contrast, Panel Z1 scores 2 of 4 and Panel Z2 scores 1 of 3. Neither reaches the pre-specified threshold (Figure 4).

**Figure 4.**
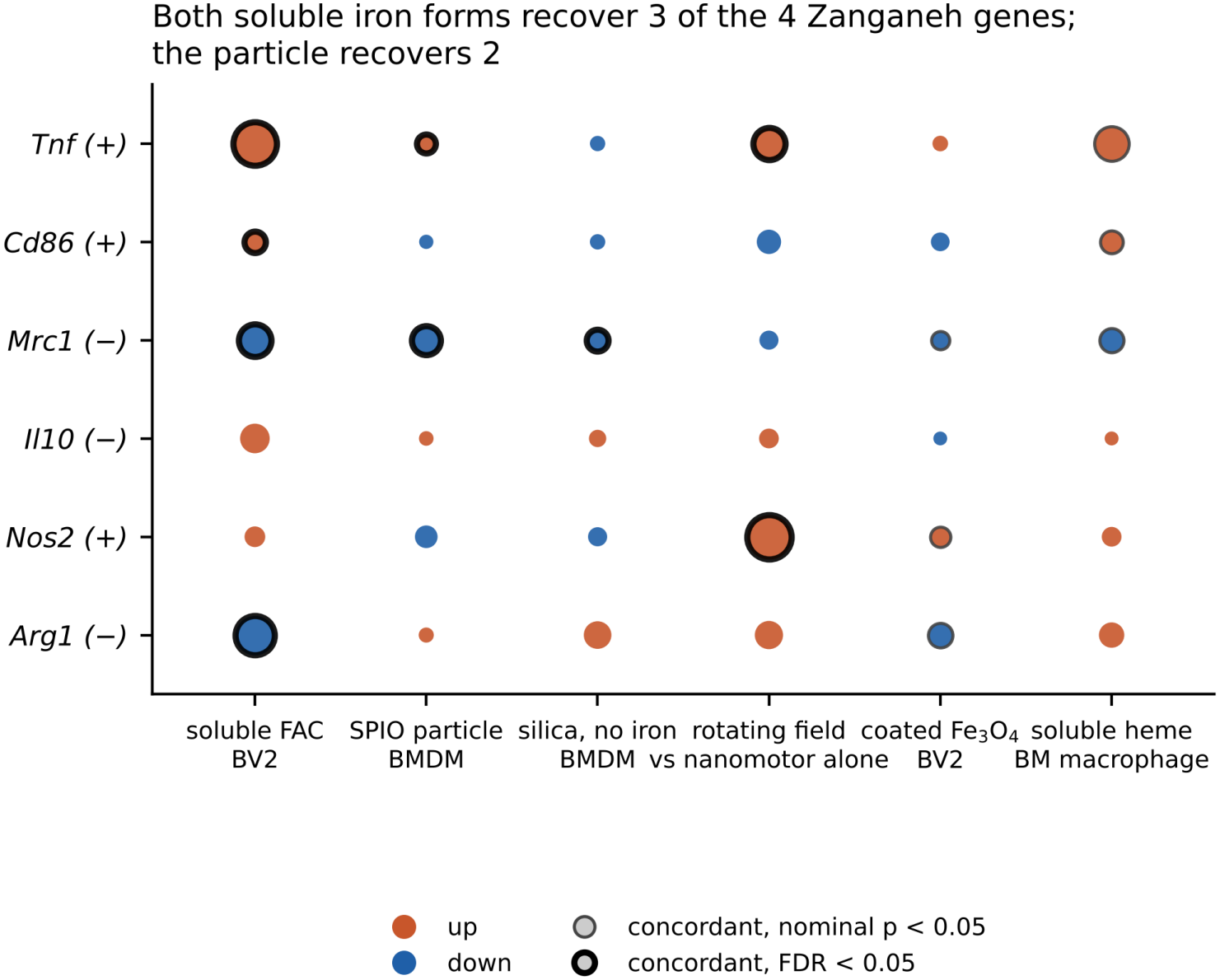
The published polarization genes. Outline marks the pre-specified recovery rule (correct direction at nominal p < 0.05); heavy outline marks genes that also clear FDR < 0.05. The bracket gives the direction claimed in the source publications.

| **Gene** | **Claim** | **SPIO vs control** | **Silica vs control** |
|---|---|---|---|
| *Tnf* | up | **+0.245** (FDR 0.046) | -0.067 (0.77) |
| *Cd86* | up | -0.021 (0.84) | -0.069 (0.61) |
| *Mrc1* | down | **-0.949** (3.4e-12) | **-0.421** (1.5e-4) |
| *Il10* | down | +0.036 (0.87) | +0.160 (0.55) |
| *Nos2* | up | **-0.473** (3.4e-3) | -0.258 (0.20) |
| *Arg1* | down | +0.057 (0.83) | **+0.837** (1.1e-3) |

Bold marks FDR < 0.05 in either direction. Recovery under the pre-specified rule additionally requires the published direction at nominal p < 0.05, which Figure 4 marks.

*Mrc1* falls convincingly under the particle, and that is a genuine recovery. It is also the least discriminating gene in the panel, recovered in 8 of the 11 scored contrasts, among them the iron-free silica arm, which halves it on the same cells and platform. *Tnf* is the only gene that moves in the published direction in an iron-specific way, and it moves 0.245 log2 units, a 1.19-fold change. That falls below the 1.5-fold threshold the originating study applied to these same arrays, which is why its own analysis lists *Tnf*, *Il12a* and *Il6* as not significantly altered by either particle alone (29). The recovery is real under the pre-specified rule, which sets no effect-size floor, and small under the one the data’s authors used. *Nos2*, reported as induced, is suppressed. *Cd86* and *Il10*, half of the ferumoxytol panel, do not move at all.

### 3.4 The interferon effect is large and backwards

The ISGF3 module moves hard, in the direction opposite to the published mechanism (Figure 5; Supplementary Table S10).

**Figure 5.**
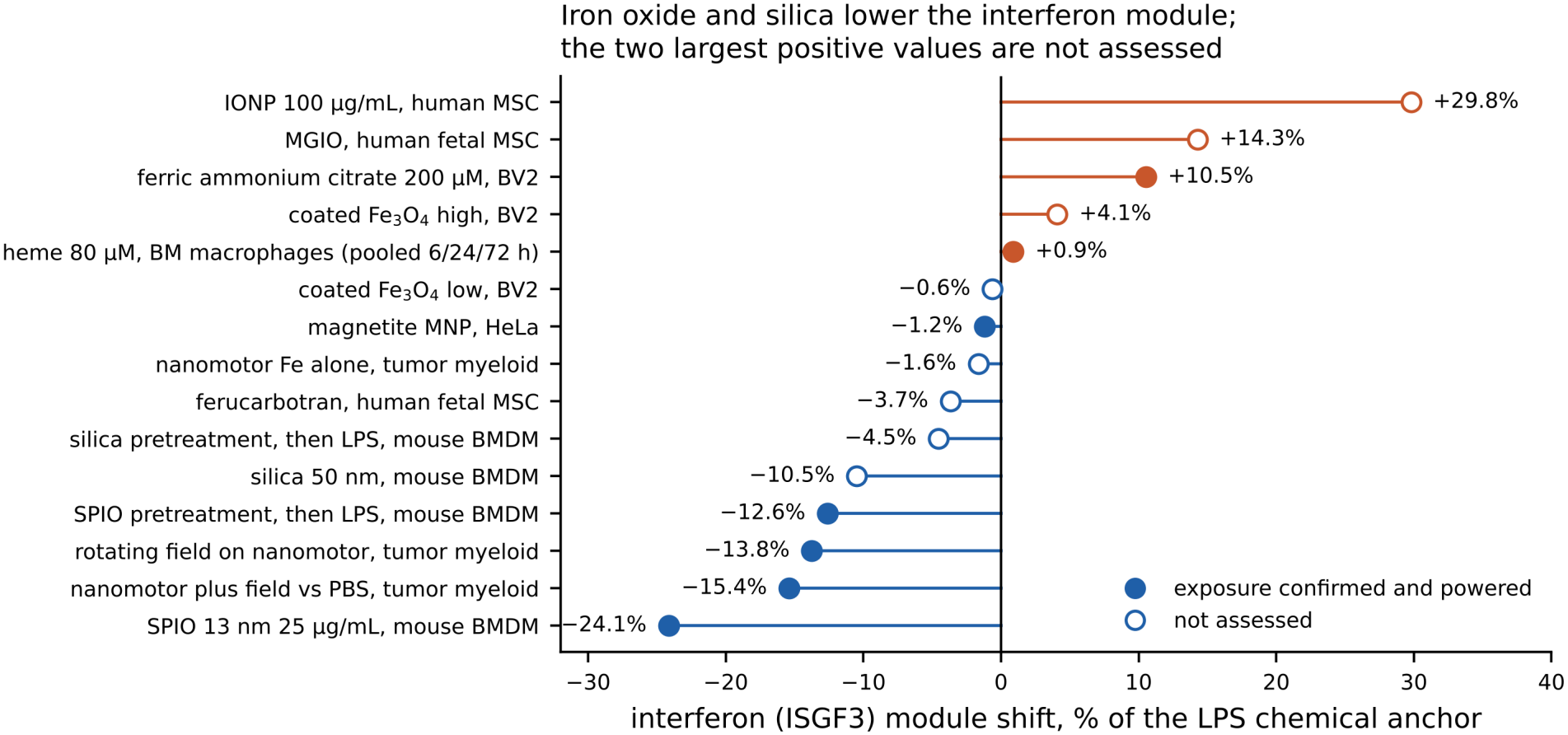
**Interferon module shift by contrast,** as a percentage of the LPS chemical anchor (mouse 0.12455, human 0.10017). Filled marks pass both gates; open marks are not assessed and their values are shown only to document that they were scored. The two iron-free silica arms are open because Panel E is negative in them by design: they are particle controls, not failed iron exposures, and Sections 3.5 and 3.8 use them as such. Fifteen contrasts are shown, each three samples per arm except the heme contrast, which pools three timepoints with a single array per arm at each (resolved by timepoint in Figure 8), and each module shift is calibrated against 1,000 size-matched random gene sets. Rows are ordered by shift, so the unassessed values at the top are not the largest confirmed effects.

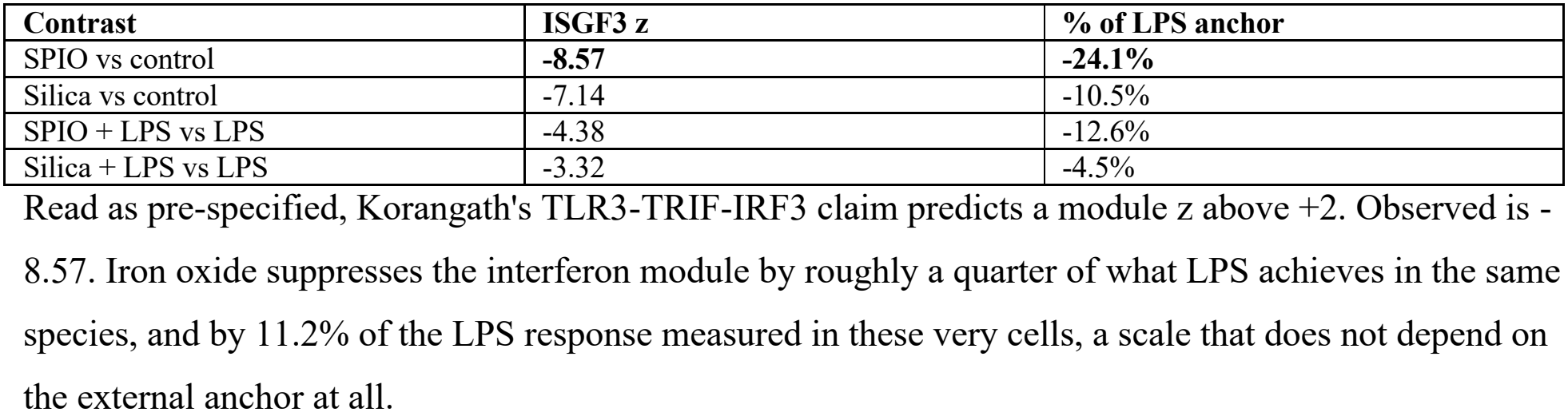

The four pathway genes of Panel Z3 say the same thing one level up. In the clean iron contrast none of the three measurable genes moves: *Ifnb1* +0.117 (p = 0.35), *Irf3* +0.008 (p = 0.88) and *Tlr3* -0.068 (p = 0.46), with *Ticam1* absent from that array. The one admissible soluble ferric iron exposure, BV2 microglia treated with 200 uM ferric ammonium citrate against control at three samples per arm (GSE349319), clears both gates with Panel E 6 of 6 and 5,705 genes at FDR < 0.05 (Supplementary Table S12); it scores 0 of 4. The one contrast in which these genes do move is iron oxide pre-loading followed by an LPS challenge, and two of the three move against the claim: *Ifnb1* falls 0.587 (p = 1.9e-4) and *Tlr3* falls 0.455 (p = 4.1e-7), while *Irf3* rises 0.160 (p = 0.025). Across the ten contrasts in which Panel Z3 is measurable, none recovers more than one of its genes (Supplementary Table S9). The pathway the claim names is not engaged in the direction the claim requires.

The authors who generated this dataset reached the same conclusion from it. Their analysis reports that SPIO pretreatment down-regulated interferon signaling in the LPS response, naming *Isg15*, *Isg54*, *Ifi44*, *Irf7* and *Gbp2*, and concludes that SPIO leads to decreased interferon-dependent activation (29). What we add is a number against a chemical anchor, the demonstration that the suppression is present with no LPS challenge at all, and the controls that say what it is and is not specific to.

### 3.5 Iron scales a particle program rather than redirecting it

Across the 5,203 genes significant in either arm, the SPIO and silica log fold changes correlate at **Spearman rho = 0.647** (Figure 6A; Supplementary Table S11). The pre-specified threshold for calling the response generic was 0.5, and it is met. The arms are not equivalent in size: the regression slope is 1.56 and the RMS log fold change is 0.428 for SPIO against 0.176 for silica, a ratio of **2.44**. The source study reported the same shared program among LPS-modulated genes, at Spearman r = 0.707 between the silica and SPIO pretreatment responses (29).

**Figure 6.**
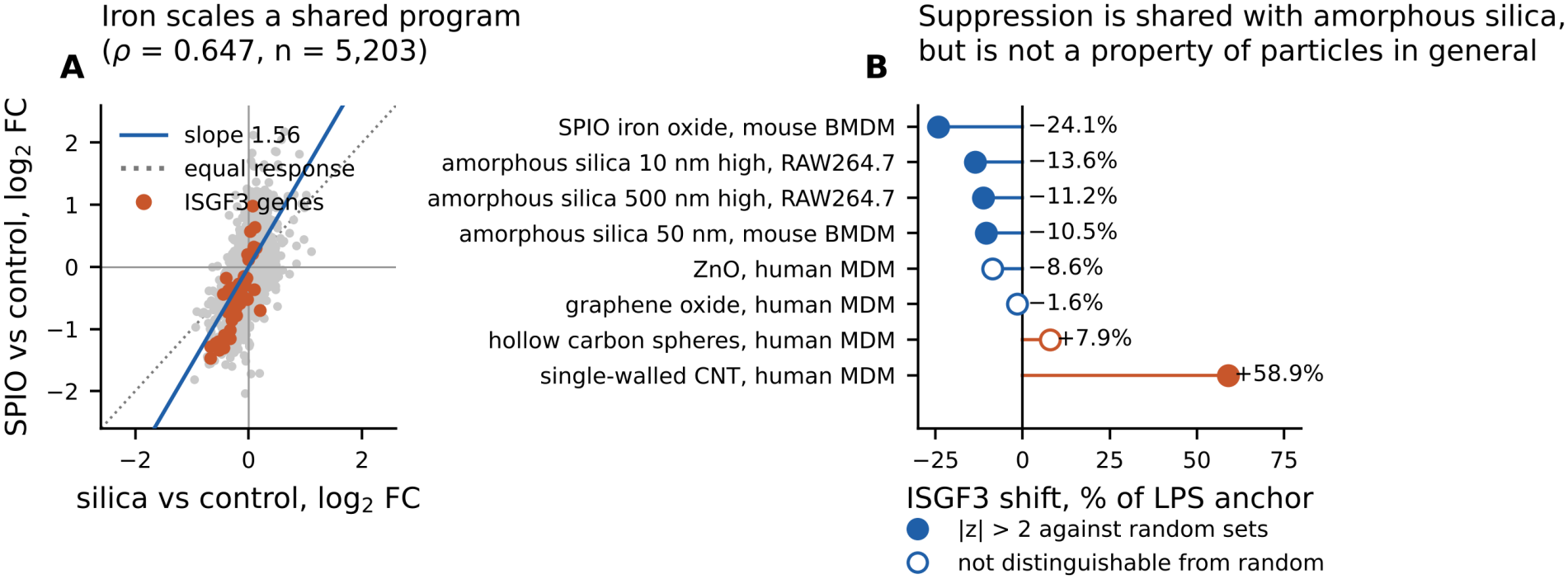
Iron scales a particle program that is not generic to particles. **(A)** SPIO against silica log2 fold changes in the same cells and on the same platform, across the 5,203 genes significant in either arm; orange marks ISGF3 module genes. **(B)** Module shift for the carbon and ZnO contrasts, the three highest-dose amorphous silica contrasts and the iron oxide contrast, on one scale. The full silica dose series is in Supplementary Table S14. Filled marks exceed |z| = 2 against size-matched random sets.

Regressing the silica component out leaves an iron-specific residual. Panel Z is not recovered in it (Z1 2 of 4, Z2 1 of 3, unchanged), Panel E is (3 of 5), and the 48 ISGF3 genes in that set sit at a residual mean log2 fold change of **-0.129**, against the genome-wide residual mean of zero. The interferon suppression has a genuine iron-specific component. The polarization claim does not.

### 3.6 An inflammatory context does not rescue the claim for iron

Both published experiments carried an inflammatory background, which suggests iron needs one to polarize. Under LPS, SPIO does score Panel Z1 at 3 of 4. So does silica, 3 of 4. Both particles damp the LPS interferon response, by -12.6% and -4.5% of the anchor against the +214.8% that LPS itself produces in these cells (Figure 7). Whatever particles do to an LPS response, iron is not what distinguishes it.

**Figure 7.**
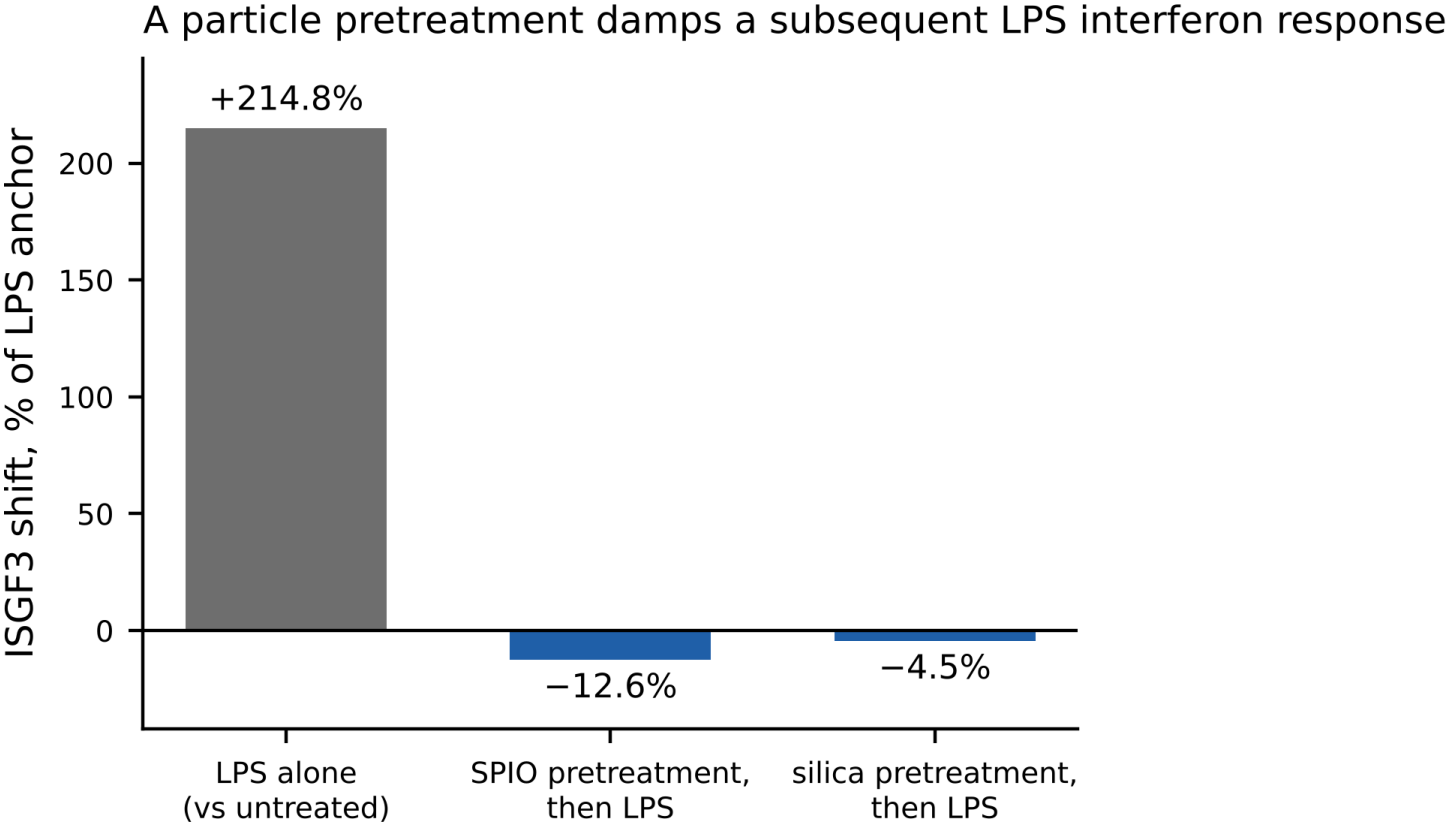
A particle pretreatment damps a subsequent LPS interferon response. The LPS response measured in these cells, and the effect of a 24 h particle pretreatment, washed out before the challenge, on that response, on one scale. All three contrasts come from GSE44294 with three samples per arm.

### 3.7 Soluble iron in the same lineage suppresses the module later and less

The sharpest test of whether the suppression belongs to the iron or to the particle is a soluble iron exposure in the same cell lineage. GSE46983 (32) treated GM-CSF-cultured bone-marrow macrophages with 80 uM heme against vehicle at 6, 24 and 72 h, with a single array per arm at each timepoint. Both series profile bone-marrow macrophages, but GSE44294 raises them in L929-conditioned medium and GSE46983 in GM-CSF, so the lineage is matched approximately rather than exactly. It clears the gate through the module route (Panel E z = 2.91; 177 DE genes), driven by the two largest iron-handling effects in the whole corpus: *Hmox1* +2.590 and *Slc40a1* +2.306 (Supplementary Table S13).

Pooled across its three timepoints, the ISGF3 module sits at **+0.9% of anchor, z = 0.35**. That average conceals a change of sign (Figure 8; Supplementary Table S21). At 6 h heme raises the module by 33.2% of anchor (random-set z = 8.8); at 24 h it suppresses it by 14.2% (z = -4.0) and at 72 h by 16.3% (z = - 4.3). Each timepoint clears an absolute z of 2 by a wide margin, and the smallest shift detectable at a single timepoint runs from 7.1% to 7.7% of anchor across the three (Supplementary Table S21), below every observed value, so the pooled value is a cancellation of two real signals of opposite sign rather than an absent effect. Exposure persists throughout: *Hmox1* and *Slc40a1* are both above +2.2 log2 units at 72 h, so the late suppression occurs while the cells are still handling iron.

**Figure 8.**
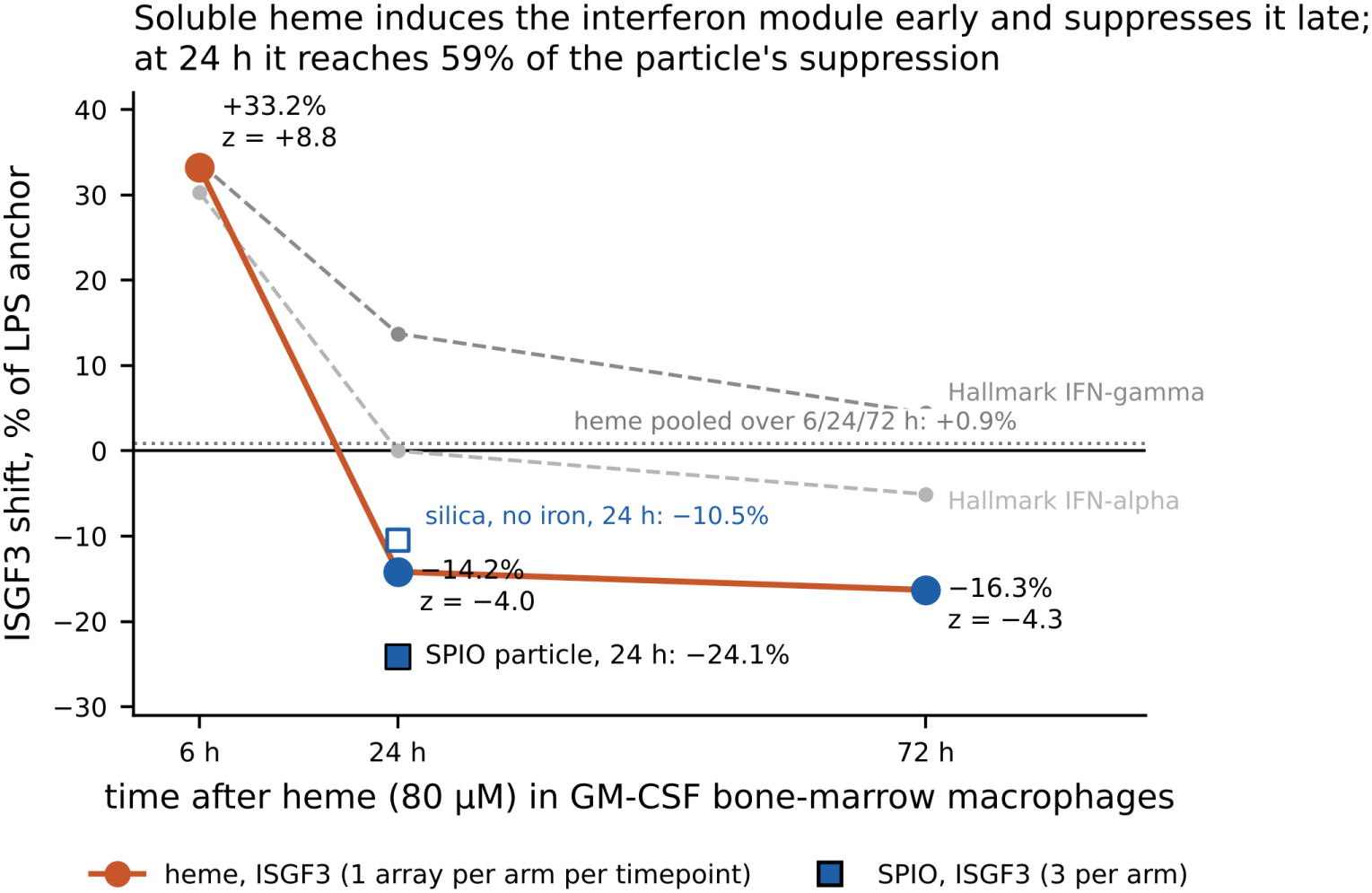
Soluble heme produces a biphasic interferon response. ISGF3 module shift for 80 uM heme against vehicle in GM-CSF bone-marrow macrophages (GSE46983) at 6, 24 and 72 h, with a single array per arm at each timepoint; the dotted line marks the pooled stratified value (+0.9%). Filled marks exceed an absolute z of 2 against 1,000 size-matched random gene sets. Grey traces give the Hallmark interferon-alpha and interferon-gamma sets for the same contrast. The SPIO contrast (24 h exposure, three arrays per arm) and the iron-free silica arm are marked at their exposure time for reference.

At 24 h, the timepoint matched to the SPIO exposure, soluble heme suppresses the module to 59% of the particle’s depth (-14.2% against -24.1%), and the two late timepoints average -15.2%. Soluble iron in the same lineage therefore does suppress the interferon module, after first inducing it. What separates the particle at the matched timepoint is depth, not presence or absence. Whether the particle also passes through an early induction cannot be asked of GSE44294, which has one timepoint. Because each heme timepoint rests on one array per arm, its z measures how specifically the module moves against random gene sets, not how reproducible the shift is across replicates.

### 3.8 The suppression is shared with silica but is not generic to particles

An independent dataset on the same array platform as GSE44294 (29) exposed RAW264.7 macrophages to amorphous silica of two sizes at three doses each (33). **All six contrasts suppress the module, with a dose gradient**: -5.0%, -11.0% and -13.6% for 10 nm at low, mid and high dose, and -4.9%, -8.9% and -11.2% for 500 nm (Figure 6B; Supplementary Table S14). Silica therefore reproduces the effect in a second dataset, dose-dependently, with no iron present.

Particulate exposure in general does not. In primary human monocyte-derived macrophages, single-walled carbon nanotubes move the same module **+58.9%** (z = 8.6) (34), hollow carbon spheres +7.9% and graphene oxide -1.6% (both with zero DE genes), and ZnO -8.6% (z = -1.0) (35). The module can move upward by more than half an anchor in these cells, so its downward movement under silica and iron oxide is not a floor effect or an artifact of particle exposure. The suppression is shared by amorphous silica and iron oxide, both phagocytosed and lysosome-burdening (36, 37), and not by the carbon materials in this corpus, which were assayed in human macrophages, so uptake as such is not what separates them. The magnitude ordering, SPIO above silica, holds across two datasets.

### 3.9 The two iron forms move different interferon genes

Across the 74 ISGF3 genes measurable in both, the SPIO and soluble-iron log fold changes correlate at **rho = 0.11**, and 36 of the 74 move in opposite directions (Figure 9; Supplementary Table S17). The sign difference is not one program read backwards; the two exposures engage largely different members of the module. Soluble ferric iron drives *Il6* +6.30 and *Cxcl10* +3.77, and *Cxcl10* is itself among the genes the particle suppresses.

**Figure 9.**
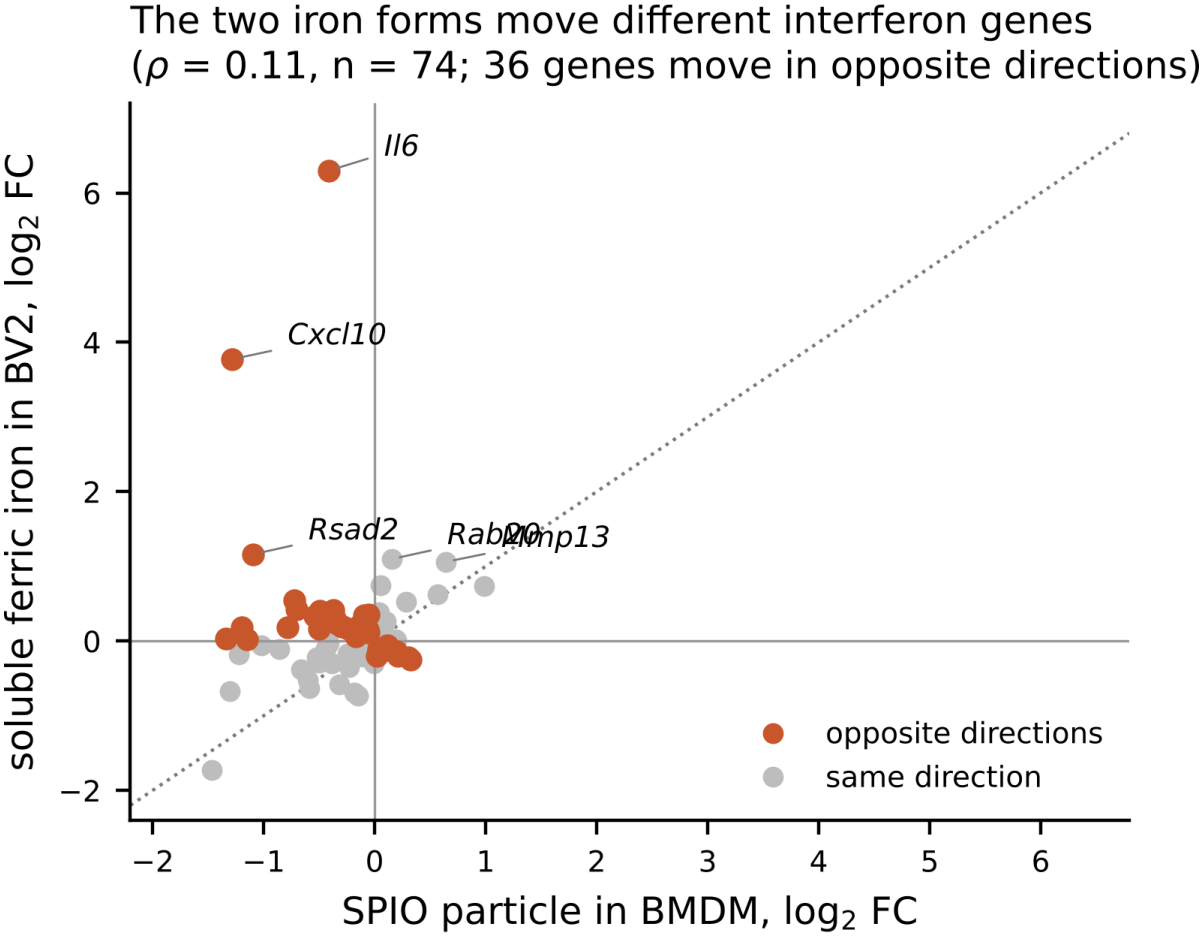
The two iron forms move different interferon genes. ISGF3 module genes measurable in both the SPIO and soluble ferric iron contrasts. Orange marks genes moving in opposite directions. The five largest soluble-iron effects are labeled.

Amplitude does not predict the sign. The two largest responses in the corpus, 5,023 genes for SPIO and 5,705 for soluble ferric iron, sit at opposite extremes of the module axis (Figure 10).

**Figure 10.**
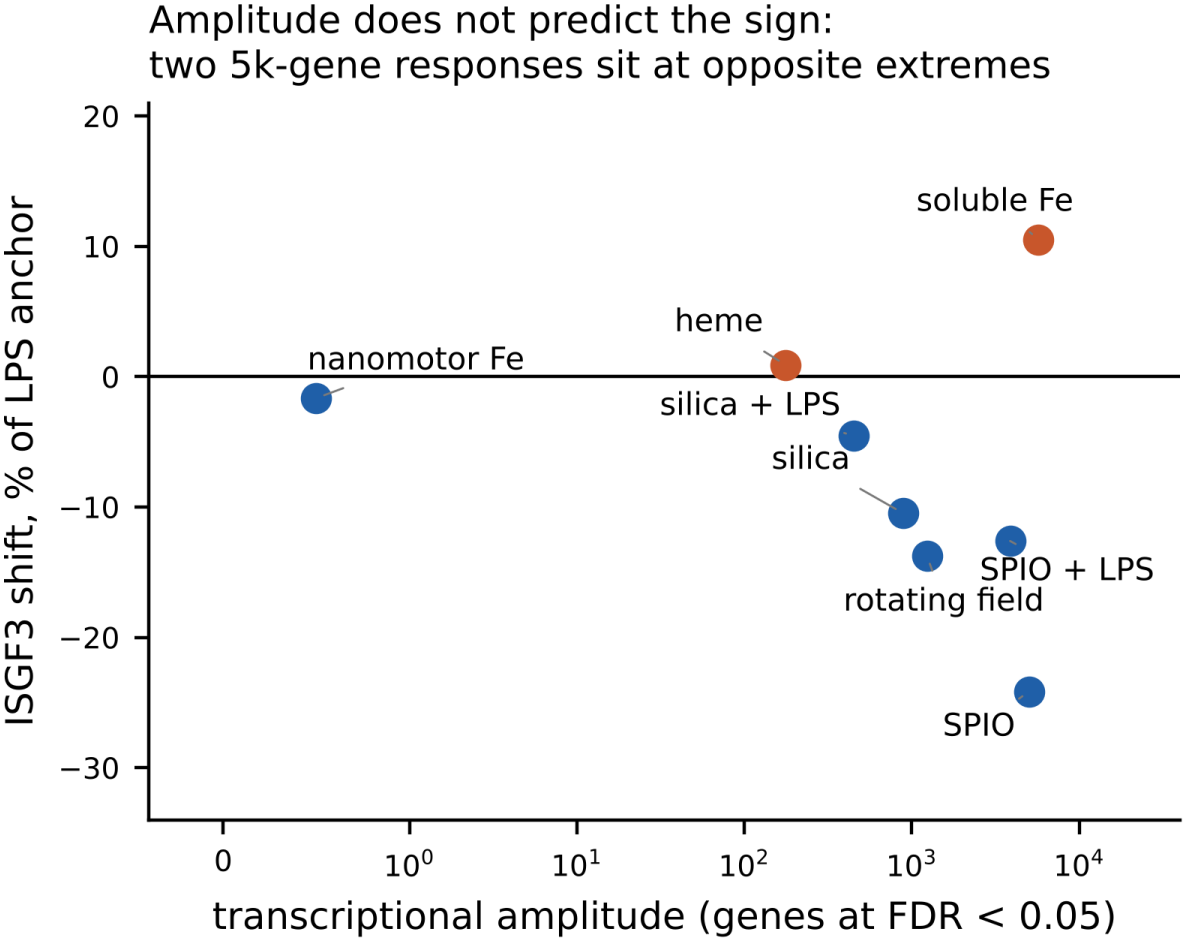
Amplitude does not predict sign. Module shift against the number of genes at FDR < 0.05 for the GSE44294, GSE275018 and soluble-iron contrasts, on a log amplitude axis with zero at the floor.

### 3.10 What the published panels track

Both soluble iron forms recover three of the four Zanganeh genes under the pre-specified rule; the particle recovers two; iron-free silica recovers one (Figure 4). The gene that separates them is *Cd86*, recovered only by the two soluble exposures. For heme the call is made on the test pooled across timepoints, and the single-array timepoints disagree: by 72 h *Arg1* and *Il10* have moved against the claim, as expected of the differentiation program the series was designed to study (32). *Mrc1* is recovered in 8 of the 11 scored contrasts, the iron-free silica arm included, so it carries little information about iron.

The interferon axis splits the two soluble forms. Soluble ferric iron in microglia raises the module +10.5%; soluble heme in bone-marrow macrophages averages +0.9% over a course that rises at 6 h and falls below zero by 24 h. Whether the difference is the cell type, the iron species, the dose or the timing, the corpus cannot say.

### 3.11 Non-myeloid cells and a negative

Four contrasts test iron oxide in human non-myeloid cells. Only one is admissible: magnetite in HeLa (38), 243 DE genes, Panel E 3 of 6, ISGF3 -1.2% of the human anchor. Mesenchymal stromal cells at 100 ug/mL for seven days (39) return zero DE genes and Panel E 0 of 6, so iron did not load (Supplementary Table S12).

We attempted to add a human primary soluble-iron arm from hemin-treated monocytes across five paired donors. At 24 h it gives 394 DE genes but fails the exposure gate on both routes (Panel E 2 of 5 genes, module z = -0.30), with *SLC40A1* down and *TFRC* up (Supplementary Table S15). We report it as not assessed. Human primary macrophages loaded with iron remain absent from the public record.

### 3.12 The suppression survives three module definitions; the induction does not

Every result above uses one ISGF3 definition. Rescoring the six admissible mouse contrasts on two independently derived sets, Hallmark interferon-alpha and Hallmark interferon-gamma, separates the two halves of the story (Supplementary Table S19).

The suppression is definition-independent. Iron oxide gives -24.1%, -24.6% and -18.7% on the three sets, with random-set z of -8.6, -8.7 and -10.0; under LPS it gives -12.6%, -12.2% and -16.6%; and both magnetomechanical field arms are negative on all three. No set returns a positive value for any particle contrast.

The induction is not. Soluble ferric iron is up on ISGF3 (+10.5%) and on interferon-gamma (+8.2%) but flat on interferon-alpha (-3.1%, z = -0.38). Pooled over its three timepoints, soluble heme is the mirror image: flat on ISGF3 (+0.9%, z = 0.35) but up on interferon-alpha (+8.4%, z = 2.95) and interferon-gamma (+17.4%, z = 8.89). The pooled heme values average a course that changes sign (Section 3.7). All three sets rise at 6 h (+33.2%, +30.3% and +33.7%); by 72 h ISGF3 and interferon-alpha are down (-16.3% and -5.1%) and interferon-gamma has fallen to +4.4% (Supplementary Table S21). What the two soluble forms share is an early induction that the particle does not show at the one timepoint measured. The late heme suppression shows that soluble iron can also suppress, later and less deeply than the particle.

Resampling each module’s gene list 2,000 times puts the iron oxide suppression at -24.1% (95% interval - 31.2% to -16.5%). The interval for the pooled heme ISGF3 shift, +0.9% (-5.8% to +7.4%), describes uncertainty over which genes define the module, not over samples or timepoints, and should not be read as evidence that heme leaves the module unmoved: the timepoints that make up that average are +33.2%, -14.2% and -16.3%.

Among the contrasts that failed the exposure gate, the effect that would have been needed to clear an absolute z of 2 is small in the well-powered ones and large in the weak ones: 2.6% of anchor for the iron-only magnetomechanical arm and 2.9% for the silica control, against 14.2% for the mesenchymal-cell arm (Supplementary Table S20). The first two were not underpowered for the module score; they failed because iron handling did not move.

## 4 Discussion

The claim that iron oxide nanoparticles polarize macrophages does not survive contact with the transcriptome, but not because iron oxide does nothing. In primary macrophages a labeling dose moves 5,023 genes. The response is not the one described.

Four findings carry the argument. The published marker panels are half-recovered at best, and the single gene that moves in an iron-specific way does so by 1.19-fold. Most of the response is shared with an iron-free particle at rho 0.647, with iron multiplying its amplitude by 2.44. The interferon axis, where the mechanistic claim is sharpest, moves 24.1% of a chemical anchor in the wrong direction. And that movement is reproduced dose-dependently by iron-free silica in a second dataset and survives two further module definitions. Soluble heme in the same lineage reaches part of it, 59% of the particle’s depth at the matched timepoint, but only after first inducing the module. The particle deepens a suppression that iron alone reaches in part, which is the same relation of particle and metal that the 2.44-fold amplitude ratio describes.

A notable feature of the strongest paper arguing for this biology is that its own controls already point here. Korangath et al. report that neither starch-coated polystyrene lacking iron nor an iron-containing dextran-coated parenteral iron agent reproduced the antitumor effect (6). Iron content was neither necessary in the coating-matched comparison nor sufficient in the iron-matched one. Their conclusion was that the effect tracks formulation. Ours is the transcriptional version of the same observation.

### 4.1 What is now located, and what is not

The suppression is partly located. It appears with amorphous silica and with iron oxide, scales with dose, and reverses sign with carbon nanotubes, so it is not a generic consequence of uptake. It is not exclusive to the particle: soluble heme in the same lineage reaches 59% of the particle’s 24 h suppression after an early induction. Calling it a particle program that iron amplifies, rather than a property of the metal alone or of the particle alone, is supported, and agrees with the amplitude ratio of Section 3.5. Which physical property amorphous silica and iron oxide share and the carbon materials lack is not identified here.

The induction is not located, and the module definition decides which soluble form appears to induce. On ISGF3 it is ferric iron and not heme; on Hallmark interferon-alpha it is heme and not ferric iron; on interferon-gamma both rise. For heme these are pooled values over a course that rises at 6 h and falls by 24 h, so the sharper question is one of timing: why soluble heme induces the module early and suppresses it late, while the particle, at the one timepoint measured, only suppresses. Ferric iron and heme also differ in iron species, cell type and dose at once, and the deposited data cannot separate them. This is the study’s open question, and the decisive experiment is a single plate: ferric ammonium citrate and a bare iron oxide nanoparticle, matched for delivered iron by elemental analysis, in one macrophage preparation, with Panel E measured in both arms and the transcriptome sampled early and late, for example at 6 h and 24 h. No such experiment exists in GEO, and the one dataset positioned to provide the within-cell-type particulate comparator carries a silica shell that prevents loading (40). Iron oxide reaches the cytosolic pool only after lysosomal degradation of the particle (41, 42), which a shell delays.

### 4.2 What the exposure control bought

Nine of thirteen pre-specified contrasts failed the exposure gate. Seven of the nine are iron exposures, including every arm of the dataset identified in advance as the study’s most important adversary; the remaining two are the iron-free silica control arms, which fail E1 by design. Without Panel E those seven would have entered the analysis as nulls, and the conclusion would have been a more confident and less defensible claim that iron does nothing.

The particle-associated fraction of GSE261778 shows why a power argument alone would not have sufficed. That contrast has 7,285 differentially expressed genes. It is not underpowered. It is not an iron-loading contrast, and only a readout of iron handling could say so.

Reanalyses of published expression studies recover the original result less often than their authors expect (43), and a substantial fraction of landmark preclinical findings has not reproduced on repetition (44). A reanalysis concluding that a perturbation had no effect owes its reader a positive control showing the perturbation occurred, and that control must be mechanistically upstream of the claimed effect rather than a restatement of it.

### 4.3 Limitations

The decisive in-vitro contrast is one experiment, three replicates per arm, on a 2013 array carrying 5 of 6 Panel E genes and 77 of 118 ISGF3 genes. The dose recorded in GEO for it, 25 mg/mL, is a thousand-fold unit error for the 25 ug/mL in the primary publication.

The soluble comparator in the same lineage is heme, not an inorganic ferric salt, and its design is thin for the weight it carries. GSE46983 has a single array per arm at each of three timepoints, so its timepoint values carry no replicate-level uncertainty. Its cells are GM-CSF bone-marrow cultures from *Spic*-IRES-EGFP reporter mice, an allele that leaves the *Spic* coding sequence intact, and the series was generated to study heme-induced SPI-C expression and differentiation toward iron-recycling macrophages (32). The late interferon suppression may therefore partly reflect that lineage program rather than iron as such. The two series also differ in how the macrophages were raised, L929-conditioned medium against GM-CSF, so the 59% figure compares depth across two differentiation states. Heme is also a distinct ligand with its own receptors and transcription factors, and its Panel E signature is dominated by *Hmox1* and *Slc40a1*, the two most heme-responsive members. It constrains the particle-versus-soluble contrast; it does not close it.

The genes that report iron handling are themselves polarization-responsive (7, 8), so a contrast that shifts macrophage state can move them without iron entering the cytosol. This is why E1 requires three of six genes in the loading direction rather than any single gene, and why we report the ferroportin and transferrin receptor directions individually in Section 3.1.

The corpus also inherits the standing confounders of nanoparticle immunology. Endotoxin carried on a particle preparation produces the same pro-inflammatory readout as the particle (45), the adsorbed protein corona changes what the cell sees (46), and coating chemistry alone can switch a macrophage response on (47). The two contrasts that carry the argument are controlled for the first of these. Kodali et al. assayed both preparations by chromogenic LAL at 100 ug/mL, found them below 0.01 EU/mL, and report that neither particle alone altered TNF-alpha, a sensitive reporter of endotoxin (29). The carbon nanotube preparation that moves the module upward was cleared by LAL and by a TNF-alpha expression test (34). Endotoxin therefore does not explain the suppression or the one contrast that reverses it. Corona composition and coating chemistry are not controlled anywhere in the corpus, and both are properties of formulation rather than of iron.

No ferumoxytol-treated macrophage transcriptome exists in GEO, as stated at the outset. We cannot say the Zanganeh genes were tested under ferumoxytol, only that they were tested under every public iron-loading macrophage transcriptome that passes an exposure control.

All results are transcript-level. Whether a 24.1% module shift changes interferon protein output or antiviral capacity is untested here. Iron oxide also acts through chemistry that leaves no transcriptional signature of its own, Fenton-type peroxidase activity (48) and iron-dependent lipid peroxidation (49), and a transcriptome does not report those. Four iron chemistries appear across the corpus and are not interchangeable, so we offer no pooled effect estimate.

What the corpus does not contain bounds the claim more than any single analysis. Six of the seven admissible contrasts are mouse; the only admissible human contrast is a non-myeloid cell line, so no human macrophage in the public record has been shown to load iron and been scored here. No admissible iron contrast carries a dose series, so the 2.44-fold amplitude ratio is a single-dose statement; the only dose series in the corpus are the silica ones. No admissible iron contrast carries a time course either, the heme contrast excepted, whose three single-array timepoints are reported both pooled and separately (Section 3.7). A fourth panel named in the pre-specification, the Laskar THP-1 marker set, was not pursued: it is a human monocytic line panel and no admissible human myeloid contrast exists to score it on. We excluded seven series that passed the keyword screen before scoring, each for a stated reason recorded in Supplementary Table S16 as five entries: three *C. elegans* SPION series, which share one entry, because the organism has no interferon system and Panel Z3 is undefined in it; one series that deposits only its treated arrays with no matched control; one with a single array per condition; one with no more than two samples per arm; and one whose particle carries a TiO2 shell with the same iron-shielding problem as the silica-coated arm.

### 4.4 Implication

Ferumoxytol is being discussed as an immunoadjuvant on the strength of a polarization claim. That claim, at the transcriptional level and at a labeling dose, is carried by a response to particulate matter with iron setting the gain, and the interferon arm of the proposed mechanism runs backwards. If the therapeutic effect is real, the reasoning that attributes it to iron-driven M1 polarization needs a different foundation, and the obvious candidate is the formulation dependence the primary literature has already reported.

## 5 Data and code availability

All data analyzed here are public. The 134 screened series, the seven admissible contrasts and every per-gene result are listed in Supplementary Tables S1 to S21, indexed in `Supplementary_index.csv`. The `code/` folder holds the scoring library, the second-axis analysis, the module-robustness run, the heme timepoint decomposition and a script that redraws every figure from those tables. We scored thirty-five contrasts from thirteen accessions. The seven admissible contrasts come from GSE44294, GSE275018, GSE349319, GSE46983 and GSE15248; five are iron exposures and two are the GSE275018 field arms, which carry iron in both arms and are internal references rather than iron contrasts. The iron contrasts that were scored but failed the exposure gate come from GSE261778, GSE154250, GSE80695, GSE13975 and GSE110947. The non-iron particle comparators, to which Panel E does not apply and which were therefore never candidates for admission, come from GSE13005, GSE83516 and GSE39330. All 134 screened series, including the seven excluded with a stated reason, are in Supplementary Table S1 and Table S16. Expression matrices were retrieved from GEO and ArrayExpress; SHA-256 checksums and source URLs for every downloaded matrix are recorded in the cache manifest.

The pre-specification with its dated amendment (Supplementary Document D1), the admissibility verdict issued before any Panel Z value was computed (D2), the re-gate decision (D3), the screen report (D4), the scoring-library port verification against the archived prior study (D5) and the scoring library itself accompany this manuscript. Those documents denote that prior study by the letter M. It is an earlier, unpublished analysis by the same author, and the scoring library and the GSE275018 myeloid pseudobulk used here were taken from it. They also write pre-registered where this manuscript writes pre-specified: the criteria were fixed and dated before any expression matrix was scored, and were not deposited in a third-party registry.

## Author contributions

L.Y.: methodology, formal analysis, writing — original draft, and writing — review and editing. C.Z.: investigation. W.C.: validation, investigation, and writing — review and editing. M.W.: writing — review and editing. J.G.: data curation. C.W.: validation. Z.C.: conceptualization, methodology, software, visualization, supervision, and funding acquisition. The authors read and approved the submitted version.

## Generative AI statement

The authors used Claude (Anthropic), accessed through a Claude-based agentic analysis environment, during the preparation of this work. Its use covered debugging the R and Python analysis code described in Section 2, running the GEO and ArrayExpress screen, assembling and checking the dataset inventory and the reference list. All gene panels, contrasts, admissibility criteria and statistical choices were specified by the authors and were fixed and dated before any expression matrix was scored. Every numerical result reported here was produced by the deposited code and checked by the authors against the supplementary tables. The authors take full responsibility for the content of this manuscript.

