## Supplementary material for "An iron oxide nanoparticle reprograms a macrophage through a particle program that iron amplifies": build_versioned.py

```
"""Build versioned DOCX for the manuscript and the supplementary material.

Each run writes the next version: Manuscript_Fe_v1.docx, _v2.docx, ...
and Supplementary_Fe_v1.docx, _v2.docx, ...   Nothing is overwritten.

Usage:  python build_versioned.py [--version N]
"""
import os, re, sys, glob, datetime
import docx
from docx.shared import Pt, Inches, RGBColor
from docx.enum.text import WD_ALIGN_PARAGRAPH
from docx.oxml.ns import qn
from PIL import Image

HERE = os.path.dirname(os.path.abspath(__file__))
FONT = "Times New Roman"

def next_version():
    if "--version" in sys.argv:
        return int(sys.argv[sys.argv.index("--version") + 1])
    used = [int(m.group(1)) for f in glob.glob(os.path.join(HERE, "*_v*.docx"))
            for m in [re.search(r"_v(\d+)\.docx$", f)] if m]
    return max(used) + 1 if used else 1

def new_doc():
    d = docx.Document()
    s = d.sections[0]
    for a in ("top_margin", "bottom_margin", "left_margin", "right_margin"):
        setattr(s, a, Inches(1))
    return d

def inline(p, text, size=11):
    text = re.sub(r"\\(.)", r"\1", text)
    for tok in re.split(r"(\*\*[^*]+\*\*|\*[^*]+\*|`[^`]+`)", text):
        if not tok:
            continue
        if tok.startswith("**") and tok.endswith("**") and len(tok) > 4:
            r = p.add_run(tok[2:-2]); r.bold = True
        elif tok.startswith("*") and tok.endswith("*") and len(tok) > 2:
            r = p.add_run(tok[1:-1]); r.italic = True
        elif tok.startswith("`") and tok.endswith("`") and len(tok) > 2:
            r = p.add_run(tok[1:-1]); r.font.name = "Courier New"
        else:
            r = p.add_run(tok)
        if r.font.name != "Courier New":
            r.font.name = FONT
        r.font.size = Pt(size)

def body(doc, txt, size=11, space=6, spacing=1.5, align=None):
    p = doc.add_paragraph()
    p.paragraph_format.space_after = Pt(space)
    p.paragraph_format.line_spacing = spacing
    if align is not None:
        p.alignment = align
    inline(p, txt, size)
    return p

def heading(doc, txt, level):
    p = doc.add_paragraph()
    p.paragraph_format.space_before = Pt(10); p.paragraph_format.space_after = Pt(4)
    r = p.add_run(txt); r.bold = True
    r.font.name = FONT; r.font.size = Pt({1: 14, 2: 12, 3: 11}.get(level, 11))
    return p

def md_table(doc, rows):
    cols = len(rows[0])
    tb = doc.add_table(rows=0, cols=cols); tb.style = "Table Grid"
    for i, row in enumerate(rows):
        cells = tb.add_row().cells
        for c, val in zip(cells, row):
            c.text = ""
            inline(c.paragraphs[0], val, 9)
            if i == 0:
                for r in c.paragraphs[0].runs:
                    r.bold = True
    return tb

def render_markdown(doc, md, figure_dir=None, fig_width=6.5):
    """Render a markdown subset: headings, paragraphs, lists, tables, @@FIGUREn@@."""
    blocks, buf = [], []
    for ln in md.split("\n"):
        s = ln.rstrip()
        if s.strip() == "---":
            continue
        if s.startswith("#") or s.startswith("|") or re.match(r"^\s*(\d+\.|[-*])\s+", s) or not s.strip():
            if buf:
                blocks.append(("p", " ".join(buf))); buf = []
            if s.strip():
                blocks.append(("raw", s))
        else:
            buf.append(s.strip())
    if buf:
        blocks.append(("p", " ".join(buf)))

    i = 0
    while i < len(blocks):
        kind, txt = blocks[i]
        if kind == "p":
            m = re.fullmatch(r"@@FIGURE(\d+)@@", txt.strip())
            if m and figure_dir:
                f = os.path.join(figure_dir, f"Figure{int(m.group(1))}.png")
                if os.path.exists(f):
                    p = doc.add_paragraph(); p.alignment = WD_ALIGN_PARAGRAPH.CENTER
                    w = min(Image.open(f).size[0] / 400, fig_width)
                    p.add_run().add_picture(f, width=Inches(w))
                i += 1; continue
            body(doc, txt)
        elif txt.startswith("#"):
            lvl = len(txt) - len(txt.lstrip("#"))
            heading(doc, txt.lstrip("# ").strip(), lvl)
        elif txt.startswith("|"):
            rows = []
            while i < len(blocks) and blocks[i][1].startswith("|"):
                cells = [c.strip() for c in blocks[i][1].strip("|").split("|")]
                if not all(re.fullmatch(r":?-{2,}:?", c) for c in cells):
                    rows.append(cells)
                i += 1
            if rows:
                md_table(doc, rows)
            continue
        else:
            # keep the number on ordered items (the reference list depends on it); drop bullets
            item = txt.strip() if re.match(r"^\s*\d+\.\s+", txt) else re.sub(r"^\s*[-*]\s+", "", txt)
            body(doc, item, space=2, spacing=1.15)
        i += 1

def build_manuscript(v):
    md = open(os.path.join(HERE, "Fe_sub.md")).read()
    d = new_doc()
    render_markdown(d, md, figure_dir=HERE)
    out = os.path.join(HERE, f"Manuscript_Fe_v{v}.docx")
    d.save(out)
    return out

def refresh_index_bytes():
    """Recompute the bytes column of Supplementary_index.csv from disk so it cannot drift.
    The code/ row records its file count instead of a directory size."""
    import csv
    path = os.path.join(HERE, "Supplementary_index.csv")
    rows = list(csv.DictReader(open(path, newline="", encoding="utf-8")))
    for r in rows:
        f = os.path.join(HERE, r["file"])
        if os.path.isdir(f):
            r["bytes"] = f"{len([x for x in os.listdir(f) if not x.startswith('.')])} files"
        elif os.path.exists(f):
            r["bytes"] = str(os.path.getsize(f))
    with open(path, "w", newline="", encoding="utf-8") as fh:
        w = csv.DictWriter(fh, fieldnames=list(rows[0].keys())); w.writeheader(); w.writerows(rows)

def build_supplementary(v):
    import csv
    refresh_index_bytes()
    d = new_doc()
    heading(d, "Supplementary Material", 1)
    # Title and author line are read from the manuscript source so they cannot drift
    # from it. They were hardcoded here until 2026-12-07 and silently went stale when
    # the title changed.
    _src = open(os.path.join(HERE, "Fe_sub.md")).read().splitlines()
    body(d, _src[0].lstrip("# ").strip())
    _auth = next((l.strip().strip("*") for l in _src[1:8] if l.strip().startswith("**")), "")
    if _auth:
        body(d, _auth, size=9, spacing=1.0)
    body(d, f"Version {v}. Compiled {datetime.date.today().isoformat()}.", size=9, spacing=1.0)

    heading(d, "Contents", 2)
    idx = list(csv.DictReader(open(os.path.join(HERE, "Supplementary_index.csv"))))
    rows = [["Item", "File", "Description"]]
    for r in idx:
        rows.append([r["item"], r["file"], r["description"]])
    md_table(d, rows)
    body(d, "Data tables are supplied as comma-separated files so that every value stays "
            "machine-readable; this document carries their descriptions and the narrative "
            "documents in full.", size=9, spacing=1.15)

    for doc_file in sorted(glob.glob(os.path.join(HERE, "DocD*.md"))):
        tag = os.path.basename(doc_file).split("_")[0].replace("Doc", "")
        d.add_page_break()
        heading(d, f"Supplementary Document {tag}", 1)
        render_markdown(d, open(doc_file).read())

    code_readme = os.path.join(HERE, "code", "README.md")
    if os.path.exists(code_readme):
        d.add_page_break()
        heading(d, "Supplementary Code", 1)
        render_markdown(d, open(code_readme).read())

    out = os.path.join(HERE, f"Supplementary_Fe_v{v}.docx")
    d.save(out)
    return out

def run_checks():
    """Refuse to emit a version that fails check_manuscript.py.
    --skip-checks overrides, --warn-only reports without blocking."""
    import subprocess
    if "--skip-checks" in sys.argv:
        print("checks skipped by flag"); return
    r = subprocess.run([sys.executable, "check_manuscript.py"],
                       cwd=HERE, capture_output=True, text=True)
    out = (r.stdout + r.stderr).strip()
    if out:
        print(out)
    if r.returncode != 0 and "--warn-only" not in sys.argv:
        print("\nbuild aborted: fix the errors above, or re-run with --warn-only")
        sys.exit(1)
    print("-" * 60)


if __name__ == "__main__":
    run_checks()
    v = next_version()
    m = build_manuscript(v)
    s = build_supplementary(v)
    for f in (m, s):
        dd = docx.Document(f)
        print(f"{os.path.basename(f):28s} paragraphs {len(dd.paragraphs):4d}  "
              f"tables {len(dd.tables):2d}  figures {len(dd.inline_shapes):2d}")
```
