## Supplementary material for "An iron oxide nanoparticle reprograms a macrophage through a particle program that iron amplifies": check_manuscript.py

```
#!/usr/bin/env python3
"""Pre-build checks for Fe_sub.md. Run from Fe/submission/.

Exit 0 = clean, 1 = at least one ERROR. WARN never fails the build.
build_versioned.py calls this before writing any .docx.

Checks, in order:
  R1 reference list is well formed (every entry has journal/year/volume/page/doi)
  R2 every entry is cited, numbering ascends by first mention, no duplicate DOI
  R3 AUTHOR-NUMBER: a surname named in a sentence must be cited by its own number
  R4 ACCESSION-NUMBER: a GSE named in a sentence must be cited by its source paper
  F1 figure anchors are contiguous and ordered, one legend each
  F2 figures are first mentioned in ascending order
  F3 every panel a legend declares is cited in the body, in A-B-C order
  S1 every Supplementary Table cited exists on disk
  X1 no edit residue (literal \n, backreferences, stray markers)
  W1 house style (no em dash, American spelling, no crutch words, no defensive writing)
  N1 stated word count matches the text
  N2 inline result tables match the shipped CSVs

Known limit: R3/R4 can only verify a citation when its sentence names the
author or the accession. A citation whose sentence names neither (for example
"cleared by LAL and by a TNF-alpha expression test (34)") is not machine
checkable; those still need a human read. Keep assertions in any edit script
that rewrites citation numbers.
"""
import csv, os, re, sys

MD = "Fe_sub.md"
ERRORS, WARNINGS = [], []
def err(tag, msg):  ERRORS.append(f"[{tag}] {msg}")
def warn(tag, msg): WARNINGS.append(f"[{tag}] {msg}")

# A surname may legitimately sit next to another work's number. Each entry needs a reason.
AUTHOR_EXEMPT = {
    ("Zanganeh", 1): "the (1) in that sentence is the ferumoxytol approval, not the Zanganeh paper",
    ("Korangath", 15): "Panel Z2/Z3 name the Korangath claim; the number there is the ISGF3 module source",
    ("Korangath", 16): "same sentence, interferon-stimulated gene reference",
}
# GSE -> first author of the paper that generated it
ACCESSION_PAPER = {
    "GSE44294": "Kodali", "GSE46983": "Haldar",  "GSE13005": "Waters",
    "GSE83516": "Mukherjee", "GSE39330": "Tuomela", "GSE15248": "Khan",
    "GSE80695": "Wang",  "GSE154250": "Shin",   "GSE261778": "Korangath",
}
CRUTCH = ["Furthermore", "Moreover", "Notably", "It is worth noting", "Consequently",
          "In conclusion", "Importantly", "Additionally"]
HEDGE_VERBS = ["serves as", "serve as", "functions as", "stands as", "boasts",
               "delve", "tapestry", "testament"]
DEFENSIVE = ["is worth stating", "worth naming", "not a cosmetic", "rather than assumed",
             "rather than explain it away", "which was not guaranteed",
             "rather than filing it under", "The honest reading", "offered as such",
             "stated rather than implied"]
ENUM = [r"\bFirst,", r"\bSecond,", r"\bThird,", r"\bFinally,", r"\bLastly,"]
BRITISH = ["tumour", "colour", "analyse", "behaviour", "signalling", "labelling",
           "artefact", "organisation", "utilise", "modelling"]

ABBREV = ["et al.", "e.g.", "i.e.", "cf.", "vs.", "Fig.", "Dr.", "approx.", "ca."]

def sentences(text):
    """Split on sentence ends only. Periods inside abbreviations, decimals,
    gene names and p-values must not split, or a surname and its citation land
    in different fragments and the author-number check silently passes."""
    t = re.sub(r"^\*\*Figure \d+\..*?(?=\n\n)", "", text, flags=re.S | re.M)
    t = re.sub(r"^\|.*$", "", t, flags=re.M)
    t = re.sub(r"@@FIGURE\d+@@", "", t)
    SENT = "\x00"
    t = re.sub(r"\s+", " ", t)
    for a in ABBREV:
        t = t.replace(a, a.replace(".", SENT))
    t = re.sub(r"(\d)\.(\d)", lambda m: m.group(1) + SENT + m.group(2), t)
    t = re.sub(r"\b([A-Z])\.(?=\s*[A-Z]\w)", lambda m: m.group(1) + SENT, t)
    parts = re.split(r"(?<=[.])\s+", t)
    return [p.replace(SENT, ".").strip() for p in parts if p.strip()]

def cited_in(sentence):
    return {int(x) for m in re.finditer(r"\((\d{1,3}(?:, ?\d{1,3})*)\)", sentence)
            for x in m.group(1).replace(" ", "").split(",")}

def main():
    raw = open(MD, encoding="utf-8").read()
    if "\n## References\n" not in raw:
        err("R1", "no '## References' section"); return report()
    body, reftext = raw.split("\n## References\n", 1)

    # ---------- references ----------
    entries = {}
    for line in reftext.splitlines():
        m = re.match(r"^(\d+)\.\s+(.*)$", line.strip())
        if m:
            entries[int(m.group(1))] = m.group(2)
    if not entries:
        err("R1", "reference list is empty"); return report()
    n_ref = max(entries)
    if sorted(entries) != list(range(1, n_ref + 1)):
        err("R1", f"reference numbers are not 1..{n_ref}")
    dois = {}
    for n, e in entries.items():
        if not re.search(r"\.\s\d{4};\d+:[^.]+\.\s*doi:\s*\S+$", e):
            err("R1", f"entry {n} is missing journal/year/volume/page/doi: {e[:70]}")
        d = re.search(r"doi:\s*(\S+)$", e)
        if d:
            dois.setdefault(d.group(1).lower(), []).append(n)
    for d, ns in dois.items():
        if len(ns) > 1:
            err("R2", f"duplicate DOI {d} in entries {ns}")

    order, seen = [], set()
    for m in re.finditer(r"\((\d{1,3}(?:, ?\d{1,3})*)\)", body):
        for x in m.group(1).replace(" ", "").split(","):
            k = int(x)
            if k not in seen:
                seen.add(k); order.append(k)
    missing = sorted(set(entries) - seen)
    if missing:
        err("R2", f"entries never cited: {missing}")
    unknown = sorted(seen - set(entries))
    if unknown:
        err("R2", f"citations with no entry: {unknown}")
    if order != sorted(order):
        bad = [(order[i - 1], order[i]) for i in range(1, len(order)) if order[i] < order[i - 1]]
        err("R2", f"numbering does not ascend by first mention, breaks at {bad[:5]}")

    # ---------- R3 author name must match its own number ----------
    surname_of = {n: re.match(r"([A-Z][A-Za-z'\-]+)", e).group(1) for n, e in entries.items()
                  if re.match(r"([A-Z][A-Za-z'\-]+)", e)}
    for sent in sentences(body):
        cites = cited_in(sent)
        if not cites:
            continue
        for n, sur in surname_of.items():
            if not re.search(rf"\b{re.escape(sur)}\b(?=\s+(?:et al\.|and colleagues)|'s\b)", sent):
                continue
            if n in cites:
                continue
            if all((sur, c) in AUTHOR_EXEMPT for c in cites):
                continue
            err("R3", f"'{sur}' is named but ({', '.join(map(str, sorted(cites)))}) "
                      f"is cited; its own entry is ({n}). Sentence: {sent[:110]}")

    # ---------- R4 accession must cite its source paper ----------
    for sent in sentences(body):
        cites = cited_in(sent)
        if not cites:
            continue
        for acc, author in ACCESSION_PAPER.items():
            if not re.search(rf"\b{acc}\b", sent):
                continue
            want = [n for n, s in surname_of.items() if s == author]
            if want and not (set(want) & cites) and not any(
                    (author, c) in AUTHOR_EXEMPT for c in cites):
                warn("R4", f"{acc} cites ({sorted(cites)}) but its source paper "
                           f"{author} is entry {want}. Sentence: {sent[:95]}")

    # ---------- R4b accession immediately followed by a number ----------
    for m in re.finditer(r"\b(GSE\d+)\s*\((\d{1,3}(?:, ?\d{1,3})*)\)", body):
        acc = m.group(1)
        cites = {int(x) for x in m.group(2).replace(" ", "").split(",")}
        author = ACCESSION_PAPER.get(acc)
        if not author:
            continue
        want = {n for n, sur in surname_of.items() if sur == author}
        if want and not (want & cites):
            err("R4", f"{acc} ({sorted(cites)}) is attributed to the wrong entry; "
                      f"its source paper {author} is {sorted(want)}")

    # ---------- figures ----------
    anchors = [int(m.group(1)) for m in re.finditer(r"@@FIGURE(\d+)@@", body)]
    if anchors != list(range(1, len(anchors) + 1)):
        err("F1", f"figure anchors are not 1..N in order: {anchors}")
    legends = {}
    for m in re.finditer(r"^\*\*Figure (\d+)\.(.*?)(?=\n\n)", body, re.S | re.M):
        legends[int(m.group(1))] = m.group(2)
    if sorted(legends) != anchors:
        err("F1", f"legends {sorted(legends)} do not match anchors {anchors}")

    nolegend = re.sub(r"^\*\*Figure \d+\..*?(?=\n\n)", "", body, flags=re.S | re.M)
    mentions = [(int(m.group(1)), m.group(2)) for m in
                re.finditer(r"Figure\s+(\d+)([A-Z])?", nolegend)]
    firstfig = []
    for n, _ in mentions:
        if n not in firstfig:
            firstfig.append(n)
    if firstfig != sorted(firstfig):
        err("F2", f"figures are not first mentioned in order: {firstfig}")
    for n in anchors:
        if n not in firstfig:
            err("F2", f"Figure {n} is never cited in the body")
    for n, lg in legends.items():
        declared = sorted(set(re.findall(r"\*\*\(([A-Z])\)\*\*", lg)))
        if not declared:
            continue
        used = [p for k, p in mentions if k == n and p]
        for p in declared:
            if p not in used:
                err("F3", f"Figure {n}{p} is declared in the legend but never cited")
        seq = [p for p in used if p in declared]
        firstuse = []
        for p in seq:
            if p not in firstuse:
                firstuse.append(p)
        if firstuse != sorted(firstuse):
            warn("F3", f"Figure {n} panels are first cited out of order: {firstuse}")

    # ---------- supplementary tables ----------
    here = set(os.listdir("."))
    for m in sorted({m.group(1) for m in re.finditer(r"Tables?\s+(S\d+)", body)}):
        if not any(f.startswith("Table" + m + "_") for f in here):
            warn("S1", f"Table {m} is cited but no Table{m}_*.csv is in this folder")

    # ---------- residue ----------
    for pat, label in [(r"\\n", "literal backslash-n"), (r"\\\d", "regex backreference"),
                       (r"\{\{", "unresolved template marker"), (r"XXPLACEHOLDER", "placeholder")]:
        if re.search(pat, raw):
            err("X1", f"{label} left in the manuscript")
    if raw.count("**") % 2:
        warn("X1", "odd number of ** markers")

    # ---------- style ----------
    # the em dash rule is a prose rule; CRediT role names ("writing - original draft"
    # rendered with an em dash) are a fixed vocabulary, so the scan stops at the
    # declarations.  Everything else below still sees the whole body.
    prose = re.split(r"\n## (?:Author contributions|Funding)\n", body)[0]
    if "\u2014" in prose:
        err("W1", f"em dash appears {prose.count(chr(0x2014))} time(s) in the body")
    for w in BRITISH:
        if re.search(rf"\b{w}", body, re.I):
            err("W1", f"British spelling '{w}' in the body")
    for w in CRUTCH + HEDGE_VERBS + DEFENSIVE:
        if w in body:
            err("W1", f"flagged phrase '{w}' ({body.count(w)}x)")
    for p in ENUM:
        if re.search(p, body):
            warn("W1", f"mechanical enumeration {p!r}")

    # ---------- word count ----------
    m = re.search(r"and references\):\s*([\d,]+)\.", body)
    if m and "## 1 Introduction" in body:
        txt = body.split("## 1 Introduction", 1)[1]
        txt = re.sub(r"^\*\*Figure \d+\..*?(?=\n\n)", "", txt, flags=re.S | re.M)
        txt = re.sub(r"^\|.*$", "", txt, flags=re.M)
        measured = len(re.findall(r"\b[\w'-]+\b", re.sub(r"@@FIGURE\d+@@", "", txt)))
        stated = int(m.group(1).replace(",", ""))
        if abs(stated - measured) > 0.15 * measured:
            warn("N1", f"stated word count {stated:,} vs measured {measured:,}")

    # ---------- inline tables vs shipped CSVs ----------
    check_inline_tables(body)
    return report()

def _load(fn):
    path = [f for f in os.listdir(".") if f.startswith(fn)]
    if not path:
        return None
    with open(path[0], newline="", encoding="utf-8") as fh:
        return list(csv.DictReader(fh))

def check_inline_tables(body):
    specs = [("| Gene | Expected | SPIO vs control", "TableS8_", "symbol"),
             ("| Gene | Claim | SPIO vs control",    "TableS9_", "gene")]
    arms = [("GSE44294_SPIOvsCON", 2), ("GSE44294_SilicavsCON", 3)]
    for anchor, prefix, genecol in specs:
        rows = _load(prefix)
        if rows is None or anchor not in body:
            warn("N2", f"skipped {prefix} cross-check (file or table not found)"); continue
        block = body[body.index(anchor):]
        lines = []
        for ln in block.splitlines()[1:]:
            if ln.startswith("|"):
                lines.append(ln)
            elif lines:
                break
        for ln in lines:
            cells = [c.strip() for c in ln.strip("|").split("|")]
            if set(cells[0]) <= set("-: "):
                continue
            gene = cells[0].strip("*")
            for cid, col in arms:
                if col >= len(cells):
                    continue
                mm = re.search(r"([+-]?\d+\.\d+)", cells[col].replace("**", ""))
                if not mm:
                    continue
                ref = [r for r in rows if r.get("contrast_id") == cid
                       and r.get(genecol, r.get("gene")) == gene]
                if not ref:
                    warn("N2", f"{gene} / {cid} not found in {prefix}"); continue
                if abs(float(ref[0]["logFC"]) - float(mm.group(1))) > 6e-4:
                    err("N2", f"{gene} {cid}: manuscript {mm.group(1)} vs table {ref[0]['logFC']}")

def report():
    for w in WARNINGS: print("WARN  " + w)
    for e in ERRORS:   print("ERROR " + e)
    print(f"\n{len(ERRORS)} error(s), {len(WARNINGS)} warning(s)")
    return 1 if ERRORS else 0

if __name__ == "__main__":
    sys.exit(main())
```
