## Supplementary material for "An iron oxide nanoparticle reprograms a macrophage through a particle program that iron amplifies": 01_fe_score_lib.R

```
# 01_fe_score_lib.R - scoring and testing library for the iron/macrophage reanalysis.
# Ported from the scoring library of the earlier magnetomechanical study, with these changes:
#  (1) gene-level directional concordance test added (one-sided exact binomial for
#      Panels E / Z1 / Z2 / Z3g)
#  (2) DESeq2 branch added for count matrices (the earlier library had limma only)
#  (3) module scoring, the null of 1,000 size-matched random gene sets and the permutation
#      test are line-for-line identical to the earlier library; no detection filter is applied
suppressMessages({library(singscore); library(limma)})

# RIO is the folder holding in/ and out/. A calling script may set it first;
# otherwise it defaults to the FE_RIO environment variable or the working directory.
if (!exists("RIO")) RIO <- Sys.getenv("FE_RIO", ".")

# ---------- expression matrix preparation (no detection filter; for duplicated symbols
#            the row with the highest mean is kept) ----------
prep_expr <- function(mat, scale_type) {
  mat <- as.matrix(mat); mode(mat) <- "numeric"; mat[!is.finite(mat)] <- 0
  if (scale_type == "counts") {
    cs <- colSums(mat); cs[cs == 0] <- 1
    mat <- log2(t(t(mat)/cs)*1e6 + 1)
  } else if (scale_type %in% c("tpm","fpkm","norm")) {
    mat <- log2(mat + 1)
  } else if (scale_type != "log2") stop("scale_type")
  if (anyDuplicated(rownames(mat))) {
    o <- order(rowMeans(mat), decreasing=TRUE)
    mat <- mat[o, , drop=FALSE]; mat <- mat[!duplicated(rownames(mat)), , drop=FALSE]
  }
  mat
}

delta_of <- function(sc, grp, strata) {
  ds <- tapply(seq_along(sc), strata, function(i) mean(sc[i][grp[i]==1]) - mean(sc[i][grp[i]==0]))
  mean(ds, na.rm=TRUE)
}

perm_assignments <- function(grp, strata, maxn=20000) {
  st <- unique(strata)
  lists <- lapply(st, function(s) {
    idx <- which(strata == s); g <- grp[idx]; nt <- sum(g == 1)
    cmb <- combn(length(idx), nt, simplify=FALSE)
    lapply(cmb, function(k) { v <- rep(0, length(idx)); v[k] <- 1; setNames(v, idx) })
  })
  total <- prod(sapply(lists, length))
  if (total <= maxn) {
    grid <- expand.grid(lapply(lists, seq_along))
    out <- t(apply(grid, 1, function(r) { v <- rep(NA, length(grp))
      for (j in seq_along(st)) { a <- lists[[j]][[r[j]]]; v[as.integer(names(a))] <- a }; v }))
  } else {
    out <- t(replicate(maxn, { v <- rep(NA, length(grp))
      for (j in seq_along(st)) { a <- lists[[j]][[sample(length(lists[[j]]),1)]]; v[as.integer(names(a))] <- a }; v }))
  }
  list(perms=out, space=total, exhaustive=(total <= maxn))
}

# ---------- module score with a size-matched random-set null ----------
score_module <- function(expr, genes, grp, strata=NULL, nrand=1000, seed=1) {
  set.seed(seed)
  if (is.null(strata)) strata <- rep(1, length(grp))
  gg <- intersect(genes, rownames(expr))
  if (length(gg) < 5) return(data.frame(n_genes_hit=length(gg), delta=NA, se=NA,
      p_perm=NA, z_rand=NA, p_rand=NA, perm_space=NA))
  rk <- rankGenes(expr)
  s  <- simpleScore(rk, upSet=gg, centerScore=TRUE)$TotalScore
  d  <- delta_of(s, grp, strata)
  n1 <- sum(grp==1); n0 <- sum(grp==0)
  se <- suppressWarnings(sqrt(var(s[grp==1])/n1 + var(s[grp==0])/n0))
  pa <- perm_assignments(grp, strata)
  pd <- apply(pa$perms, 1, function(g) delta_of(s, g, strata))
  pperm <- mean(abs(pd) >= abs(d) - 1e-12, na.rm=TRUE)
  bg <- rownames(expr); k <- length(gg)
  rnd <- replicate(nrand, { r <- simpleScore(rk, upSet=sample(bg, k), centerScore=TRUE)$TotalScore
                            delta_of(r, grp, strata) })
  data.frame(n_genes_hit=k, delta=d, se=se, p_perm=pperm,
             z_rand=(d-mean(rnd))/sd(rnd),
             p_rand=mean(abs(rnd-mean(rnd)) >= abs(d-mean(rnd))),
             perm_space=pa$space)
}

# ---------- gene-level directional concordance (the pre-specified panel rule) ----------
# de: data.frame(gene, logFC, P.Value, adj.P.Val)
# panel: data.frame(gene, direction)  direction = +1 expected up / -1 expected down
panel_concordance <- function(de, panel) {
  m <- merge(panel, de, by="gene", all.x=TRUE)
  m$observed_dir <- sign(m$logFC)
  m$concordant   <- m$observed_dir == m$direction
  m$sig_nominal  <- !is.na(m$P.Value) & m$P.Value < 0.05
  m$hit <- m$concordant & m$sig_nominal          # pre-specified rule: expected direction and nominal p < 0.05
  meas <- sum(!is.na(m$logFC)); hits <- sum(m$hit, na.rm=TRUE)
  # one-sided exact binomial: under the null, P(expected direction and significant) = 0.05/2 = 0.025
  pbin <- if (meas>0) binom.test(hits, meas, p=0.025, alternative="greater")$p.value else NA
  list(per_gene=m, measurable=meas, hits=hits, p_binom=pbin,
       concordant_any=sum(m$concordant, na.rm=TRUE))
}

# ---------- differential expression: limma for arrays, DESeq2 for counts ----------
de_limma <- function(expr, grp, strata=NULL) {
  des <- if (!is.null(strata) && length(unique(strata))>1) model.matrix(~factor(strata)+grp) else model.matrix(~grp)
  fit <- eBayes(lmFit(expr, des), trend=TRUE)
  tt  <- topTable(fit, coef="grp", number=Inf, sort.by="none")
  data.frame(gene=rownames(tt), logFC=tt$logFC, P.Value=tt$P.Value, adj.P.Val=tt$adj.P.Val,
             stringsAsFactors=FALSE)
}

de_deseq2 <- function(counts, grp, strata=NULL) {
  suppressMessages(library(DESeq2))
  cd <- data.frame(grp=factor(ifelse(grp==1,"treat","ctrl"), levels=c("ctrl","treat")))
  frm <- ~grp
  if (!is.null(strata) && length(unique(strata))>1) { cd$strata <- factor(strata); frm <- ~strata+grp }
  dds <- DESeqDataSetFromMatrix(round(as.matrix(counts)), cd, frm)
  dds <- DESeq(dds, quiet=TRUE)
  r <- as.data.frame(results(dds, name=resultsNames(dds)[length(resultsNames(dds))]))
  data.frame(gene=rownames(r), logFC=r$log2FoldChange, P.Value=r$pvalue, adj.P.Val=r$padj,
             stringsAsFactors=FALSE)
}
```
