## Supplementary material for "An iron oxide nanoparticle reprograms a macrophage through a particle program that iron amplifies": 02_second_axis.py

```
"""Second-axis analysis: iron versus particle (Section 3.5 of the manuscript).

Reproduces Spearman rho, the OLS slope, the RMS amplitude ratio and the iron-specific
residual from TableS11, which holds the 5,203 genes significant at FDR < 0.05 in either
arm of GSE44294.

Usage:  python 02_second_axis.py  [path-to-submission-folder]   (default: the folder above code/)
"""
import os, sys, numpy as np, pandas as pd
from scipy.stats import spearmanr

sub = sys.argv[1] if len(sys.argv) > 1 else os.path.dirname(os.path.dirname(os.path.abspath(__file__)))
a2  = pd.read_csv(f"{sub}/TableS11_axis2_spio_vs_silica.csv")
mod = pd.read_csv(f"{sub}/TableS18_ISGF3_module_genes.csv")
pan = pd.read_csv(f"{sub}/TableS4_panels.csv")
mouse_module = set(mod.query("species == 'mouse'").gene)

x, y = a2.logFC_sil.values, a2.logFC_spio.values
slope, intercept = np.polyfit(x, y, 1)
resid = y - (slope * x + intercept)
isg = a2.gene.isin(mouse_module).values

print(f"genes                 {len(a2)}")
print(f"Spearman rho          {spearmanr(x, y).statistic:.3f}")
print(f"OLS slope             {slope:.3f}   intercept {intercept:+.5f}")
print(f"RMS amplitude ratio   {np.sqrt((y**2).mean()) / np.sqrt((x**2).mean()):.4f}")
print(f"residual mean, all    {resid.mean():.2e}")
print(f"residual mean, ISGF3  {resid[isg].mean():+.4f}  (n = {isg.sum()})")

# Panels on the residual: direction from the residual, significance from the raw iron arm.
# A panel gene is measurable when the raw iron-arm contrast returns a fold change for it;
# it is recovered when its residual moves in the published direction and that raw test
# reached nominal p < 0.05. Residuals carry no test of their own.
praw = {}
for f in ("TableS8_panelE_per_gene.csv", "TableS9_panelZ_per_gene.csv"):
    d = pd.read_csv(f"{sub}/{f}")
    for _, r in d[d.contrast_id == "GSE44294_SPIOvsCON"].iterrows():
        if pd.notna(r.logFC):
            praw[r.gene] = float(r["P.Value"])
r_by_gene = dict(zip(a2.gene, resid))
for pnl in ("E", "Z1", "Z2"):
    gs = pan[pan.panel == pnl]
    meas = sum(1 for _, r in gs.iterrows() if r.gene_mouse in praw)
    hits = sum(1 for _, r in gs.iterrows()
               if r.gene_mouse in praw and r.gene_mouse in r_by_gene
               and r_by_gene[r.gene_mouse] * r.direction > 0 and praw[r.gene_mouse] < 0.05)
    print(f"Panel {pnl:2s} on residual   {hits} of {meas} measurable")
```
