## Supplementary material for "An iron oxide nanoparticle reprograms a macrophage through a particle program that iron amplifies": 03_module_robustness.R

```
# Section 3.12 / Table S19: rescore the six admissible mouse contrasts on three interferon
# module definitions, with a 2,000-resample interval over each module's gene list.
# Usage:  Rscript 03_module_robustness.R        (from any folder; inputs are read from code/in/)
# Output: code/out/module_robustness.csv, to be compared with ../TableS19_module_robustness.csv
suppressMessages({library(singscore);library(limma)})
.args <- commandArgs(FALSE); .f <- sub("^--file=", "", .args[grep("^--file=", .args)])
if (length(.f)) setwd(dirname(normalizePath(.f)))
RIO <- "."; source("01_fe_score_lib.R")
gs <- read.csv(file.path(RIO,"in","genesets.csv"), stringsAsFactors=FALSE)
getset <- function(nm) strsplit(gs$genes[gs$set==nm], ";")[[1]]
probe_collapse <- function(mat, sym){ rownames(mat) <- sym; prep_expr(mat, "log2") }
load_series <- function(mpath, apath){
  raw <- read.delim(gzfile(mpath), comment.char="!", row.names=1, check.names=FALSE)
  ann <- read.delim(apath, check.names=FALSE); names(ann)[1:2] <- c("probe","symbol")
  ann <- ann[ann$symbol!="" & !is.na(ann$symbol), ]
  m <- as.matrix(raw[rownames(raw) %in% ann$probe, , drop=FALSE])
  probe_collapse(m, ann$symbol[match(rownames(m), ann$probe)])
}
C <- list()
g44 <- load_series(file.path(RIO,"in","GSE44294_series_matrix.txt.gz"), file.path(RIO,"in","GPL8321_annot.tsv"))
d44 <- read.csv(file.path(RIO,"in","design_table.csv")); d44 <- d44[d44$dataset=="GSE44294",]
arm <- function(a) d44$col[d44$arm==a]
C[["GSE44294_SPIOvsCON"]]    <- list(e=g44[,c(arm("SPIO"),arm("CON"))], g=c(rep(1,3),rep(0,3)), sp="m", st=NULL)
C[["GSE44294_SPIO-LPSvsLPS"]]<- list(e=g44[,c(arm("SPIO-LPS"),arm("LPS"))], g=c(rep(1,3),rep(0,3)), sp="m", st=NULL)
pb <- as.matrix(read.csv(file.path(RIO,"in","GSE275018_pseudobulk_myeloid.csv"), row.names=1, check.names=FALSE))
pb <- prep_expr(pb,"counts")
C[["GSE275018_RMFvsMNM"]] <- list(e=pb[,c("C_1","C_2","C_3","B_1","B_2","B_3")], g=c(1,1,1,0,0,0), sp="m", st=NULL)
C[["GSE275018_RMFvsPBS"]] <- list(e=pb[,c("C_1","C_2","C_3","A_1","A_2","A_3")], g=c(1,1,1,0,0,0), sp="m", st=NULL)
dg <- read.delim(gzfile(file.path(RIO,"in","breadth","GSE349319_FAC_200uMvsControl_deg.txt.gz")), check.names=FALSE)
cols <- c("FAC_200uM1","FAC_200uM2","FAC_200uM3","Control1","Control2","Control3")
mm <- as.matrix(dg[,cols]); rownames(mm) <- dg$gene_name; mm <- prep_expr(mm,"norm")
C[["GSE349319_FAC200uMvsControl"]] <- list(e=mm, g=c(1,1,1,0,0,0), sp="m", st=NULL)
g46 <- load_series(file.path(RIO,"in","soluble","GSE46983_series_matrix.txt.gz"), file.path(RIO,"in","soluble","GPL6246_annot.tsv"))
C[["GSE46983_Heme80uM_BMmac"]] <- list(e=g46[,c(1,3,5,2,4,6)], g=c(1,1,1,0,0,0), sp="m", st=c(1,2,3,1,2,3))
# GSE15248 (magnetite in HeLa) is not rescored here. It is the only human and the only
# non-myeloid admissible contrast, and Section 3.12 and Table S19 cover the six admissible
# mouse contrasts.
MODS <- list(ISGF3="ISG_ISGF3", IFNA="ISG_IFNA", IFNG="ISG_IFNG")
set.seed(7); B <- 2000
res <- list()
for (cn in names(C)) { x <- C[[cn]]
  rk <- rankGenes(x$e)
  for (mn in names(MODS)) {
    gset <- intersect(getset(paste0(MODS[[mn]],"_",x$sp)), rownames(x$e))
    if (length(gset) < 10) next
    stv <- if (is.null(x$st)) rep(1, length(x$g)) else x$st
    s <- score_module(x$e, gset, x$g, strata=x$st, nrand=1000, seed=1)
    sc <- simpleScore(rk, upSet=gset)$TotalScore
    d0 <- delta_of(sc, x$g, stv)
    bs <- replicate(B, { gb <- sample(gset, length(gset), replace=TRUE)
      delta_of(simpleScore(rk, upSet=unique(gb))$TotalScore, x$g, stv) })
    ci <- quantile(bs, c(.025,.975), na.rm=TRUE)
    res[[length(res)+1]] <- data.frame(contrast=cn, module=mn, n_genes=length(gset),
      delta=s$delta, z_rand=s$z_rand, p_rand=s$p_rand, lo=ci[1], hi=ci[2],
      anchor=ifelse(x$sp=="m",0.12455,0.10017))
  }
}
out <- do.call(rbind,res)
out$pct <- 100*out$delta/out$anchor; out$pct_lo <- 100*out$lo/out$anchor; out$pct_hi <- 100*out$hi/out$anchor
write.csv(out, file.path(RIO,"out","module_robustness.csv"), row.names=FALSE)
print(out[,c("contrast","module","n_genes","delta","z_rand","pct","pct_lo","pct_hi")], digits=4)

# Compare with the shipped Table S19 (random-set z may differ in the third decimal across
# singscore versions; delta and the interval should agree exactly).
ref <- read.csv(file.path("..","TableS19_module_robustness.csv"))
m <- merge(out, ref, by=c("contrast","module"), suffixes=c(".new",".ref"))
cat(sprintf("\nrows %d of %d matched; max |delta diff| %.2e; max |z diff| %.3f; max |pct diff| %.3f\n",
    nrow(m), nrow(ref), max(abs(m$delta.new-m$delta.ref)), max(abs(m$z_rand.new-m$z_rand.ref)),
    max(abs(m$pct.new-m$pct.ref))))
```
