## Supplementary material for "An iron oxide nanoparticle reprograms a macrophage through a particle program that iron amplifies": 04_figures.py

```
"""Redraw Figures 1 to 10 from the supplementary tables (Figure 8 from Table S21).

Usage:  python 04_figures.py [submission-folder] [output-folder]
Defaults: the folder above code/ for the tables, code/out/figures for the output.
Figures are written at 400 dpi; the manuscript places each at min(native, 6.5) inches.
"""
import os, sys, json
import numpy as np, pandas as pd
import matplotlib as mpl
mpl.use("Agg")
import matplotlib.pyplot as plt
from matplotlib.lines import Line2D
from scipy.stats import spearmanr

HERE = os.path.dirname(os.path.abspath(__file__))
SUB = sys.argv[1] if len(sys.argv) > 1 else os.path.dirname(HERE)
OUT = sys.argv[2] if len(sys.argv) > 2 else os.path.join(HERE, "out", "figures")
os.makedirs(OUT, exist_ok=True)
mpl.rcParams.update({"font.size": 9, "axes.titlesize": 9, "axes.labelsize": 9,
                     "xtick.labelsize": 7, "ytick.labelsize": 7, "legend.fontsize": 7,
                     "axes.spines.top": False, "axes.spines.right": False,
                     "figure.dpi": 400, "savefig.bbox": "standard",
                     "font.family": "sans-serif", "axes.unicode_minus": True})
W, GREY, O_, B_ = 6.93, "#7a7a7a", "#C8562B", "#1F5FA8"
T = lambda n: pd.read_csv(f"{SUB}/TableS{n}_" + [f for f in os.listdir(SUB)
        if f.startswith(f"TableS{n}_") and f.endswith(".csv")][0].split("_", 1)[1])
MN = lambda v: f"{v:+.1f}%".replace("-", "\u2212")
save = lambda fig, k: (fig.savefig(f"{OUT}/Figure{k}.png", dpi=400, bbox_inches="tight"), plt.close(fig))

s1, s4, s6, s9, s10 = T(1), T(4), T(6), T(9), T(10)
s11, s12, s13, s14, s16, s18 = T(11), T(12), T(13), T(14), T(16), T(18)
s8 = T(8)

# ---------- Figure 1: corpus ----------
tier = s1[[c for c in s1.columns if "tier" in c.lower()][0]].value_counts()
ks = ["A", "B", "C", "ANC", "D"]; vals = [int(tier[k]) for k in ks]
lab = {"A": "Tier A  iron only, myeloid", "B": "Tier B  iron, confounded",
       "C": "Tier C  not exogenous loading", "ANC": "non-myeloid control", "D": "not relevant"}
st = [("GEO candidates", 260, "#9e9e9e"), ("pre-screen pass", 131, "#9e9e9e"),
      ("ArrayExpress recovery", 3, O_), ("triaged", int(len(s1)), B_)]
adm = int(s6.admissible.sum()); e1f = int((~s6.E1_pass.astype(bool)).sum())
e2o = int((s6.E1_pass.astype(bool) & ~s6.E2_pass.astype(bool)).sum())
gv = [("admissible", adm, B_), ("fail exposure (E1)", e1f, O_), ("fail power only (E2)", e2o, "#bdbdbd")]
fig, axs = plt.subplots(1, 3, figsize=(W * 0.86, 2.6))
axs[0].barh(range(5), vals, color=[O_, B_, "#9e9e9e", "#bdbdbd", "#e0e0e0"])
for i, v in enumerate(vals): axs[0].text(v + 2, i, str(v), va="center", fontsize=7)
axs[0].set_yticks(range(5)); axs[0].set_yticklabels([lab[k] for k in ks], fontsize=7)
axs[0].invert_yaxis(); axs[0].set_xlabel("series"); axs[0].set_xlim(0, 105)
axs[0].set_title(f"{len(s1)} series triaged", loc="left", pad=14)
axs[1].bar(range(4), [x[1] for x in st], color=[x[2] for x in st])
for i, (_, v, _) in enumerate(st): axs[1].text(i, v + 8, str(v), ha="center", fontsize=7)
axs[1].set_xticks(range(4)); axs[1].set_xticklabels([x[0] for x in st], fontsize=7, rotation=38, ha="right")
axs[1].set_ylabel("series"); axs[1].set_ylim(0, 315); axs[1].set_title("Screen", loc="left", pad=14)
axs[2].barh(range(3), [x[1] for x in gv], color=[x[2] for x in gv])
for i, (_, v, _) in enumerate(gv): axs[2].text(v + 0.2, i, str(v), va="center", fontsize=7)
axs[2].set_yticks(range(3)); axs[2].set_yticklabels([x[0] for x in gv], fontsize=7)
axs[2].invert_yaxis(); axs[2].set_xlabel("contrasts"); axs[2].set_xlim(0, 11)
axs[2].set_title(f"Gating, {len(s6)} core contrasts", loc="left", pad=14)
for a, L in zip(axs, "ABC"):
    a.text(-0.12, 1.16, L, transform=a.transAxes, fontweight="bold", fontsize=10, va="top")
fig.tight_layout(); save(fig, 1)

# ---------- Figure 2: admissibility gate ----------
fig, ax = plt.subplots(figsize=(W * 0.74, 3.2))
frac = s6.E_hits / s6.E_measurable; nde = s6.nDE.clip(lower=0.5); ad = s6.admissible.astype(bool)
ax.axhline(100, ls="--", lw=.8, color=GREY); ax.axvline(0.5, ls="--", lw=.8, color=GREY)
ax.scatter(frac[~ad], nde[~ad], s=34, c="#bdbdbd", label="not assessed", zorder=3)
ax.scatter(frac[ad], nde[ad], s=44, c=B_, label="admissible", zorder=4)
hm = s12.query("contrast_id == 'GSE46983_Heme80uM_BMmac'").iloc[0]
ax.scatter([hm.E_hits / hm.E_meas], [hm.nDE], s=58, marker="D", c=B_, edgecolor="black", lw=.7, zorder=5)
ax.annotate("soluble heme\n(admitted via module route)", (hm.E_hits / hm.E_meas, hm.nDE),
            xytext=(0.52, 0.33), textcoords="axes fraction", fontsize=7,
            arrowprops=dict(arrowstyle="-", lw=.6, color=GREY))
ax.set_yscale("symlog", linthresh=1); ax.set_xlim(-0.08, 1.12); ax.set_ylim(-0.4, 2e4)
ax.set_xlabel("Panel E: fraction of iron genes moving with loading (E1)")
ax.set_ylabel("genes at FDR < 0.05 (E2)")
ax.set_title("Most contrasts fail the exposure gate, not the significance gate", loc="left")
ax.legend(frameon=False, loc="lower right"); save(fig, 2)

# ---------- Figures 3 and 4: panel dot plots ----------
COLS = [("GSE349319_FAC200uMvsControl", "soluble FAC\nBV2"), ("GSE44294_SPIOvsCON", "SPIO particle\nBMDM"),
        ("GSE44294_SilicavsCON", "silica, no iron\nBMDM"), ("GSE275018_RMFvsMNM", "rotating field\nvs nanomotor alone"),
        ("GSE154250_Highdose", "coated Fe$_3$O$_4$\nBV2"), ("GSE46983_Heme80uM_BMmac", "soluble heme\nBM macrophage")]
def dotplot(df, genes, expd, title, k):
    fig, ax = plt.subplots(figsize=(W * 0.80, 3.2))
    for j, (cid, _) in enumerate(COLS):
        for i, gn in enumerate(genes):
            r = df[(df.contrast_id == cid) & (df.gene == gn)]
            if len(r) == 0 or pd.isna(r.logFC.iloc[0]):
                ax.text(j, i, "n.d.", ha="center", va="center", color=GREY, fontsize=7); continue
            v, p, q = float(r.logFC.iloc[0]), float(r["P.Value"].iloc[0]), float(r["adj.P.Val"].iloc[0])
            d = int(r.direction.iloc[0]); ec, lw = "none", 0
            if p < 0.05 and v * d > 0: ec, lw = "#444444", 0.9
            if q < 0.05 and v * d > 0: ec, lw = "black", 1.8
            ax.scatter(j, i, s=min(abs(v), 2.6) * 58 + 16, c=O_ if v > 0 else B_,
                       alpha=.9, edgecolor=ec, linewidth=lw, zorder=3)
    ax.set_xticks(range(len(COLS))); ax.set_xticklabels([l for _, l in COLS], fontsize=7)
    ax.set_yticks(range(len(genes)))
    ax.set_yticklabels([f"{g} ({expd[g]})" for g in genes], fontsize=8, style="italic")
    ax.invert_yaxis(); ax.set_xlim(-.6, len(COLS) - .4); ax.set_ylim(len(genes) - .4, -.6)
    ax.set_title(title, loc="left")
    ax.legend(handles=[Line2D([], [], marker="o", ls="", color=O_, label="up"),
                       Line2D([], [], marker="o", ls="", color=B_, label="down"),
                       Line2D([], [], marker="o", ls="", mfc="#ccc", mec="#444", mew=.9, label="concordant, nominal p < 0.05"),
                       Line2D([], [], marker="o", ls="", mfc="#ccc", mec="black", mew=1.8, label="concordant, FDR < 0.05")],
              loc="upper center", bbox_to_anchor=(0.5, -0.33), ncol=2, frameon=False)
    save(fig, k)
EA = pd.concat([s8, s13.query("panel == 'E'").assign(contrast_id="GSE46983_Heme80uM_BMmac")], ignore_index=True)
ZA = pd.concat([s9, s13.query("panel in ['Z1','Z2']").assign(contrast_id="GSE46983_Heme80uM_BMmac")], ignore_index=True)
dotplot(EA, ["Fth1", "Ftl1", "Slc40a1", "Hmox1", "Tfrc", "Ncoa4"],
        dict(Fth1="+", Ftl1="+", Slc40a1="+", Hmox1="+", Tfrc="\u2212", Ncoa4="\u2212"),
        "Panel E: which contrasts actually loaded iron", 3)
dotplot(ZA, ["Tnf", "Cd86", "Mrc1", "Il10", "Nos2", "Arg1"],
        dict(Tnf="+", Cd86="+", Mrc1="\u2212", Il10="\u2212", Nos2="+", Arg1="\u2212"),
        "Both soluble iron forms recover 3 of the 4 Zanganeh genes;\nthe particle recovers 2", 4)

# ---------- Figure 5: module shift by contrast ----------
NAME = {"GSE44294_SPIOvsCON": "SPIO 13 nm 25 \u00b5g/mL, mouse BMDM", "GSE44294_SilicavsCON": "silica 50 nm, mouse BMDM",
        "GSE44294_SPIO-LPSvsLPS": "SPIO pretreatment, then LPS, mouse BMDM", "GSE44294_Silica-LPSvsLPS": "silica pretreatment, then LPS, mouse BMDM",
        "GSE275018_RMFvsMNM": "rotating field on nanomotor, tumor myeloid",
        "GSE275018_RMFvsPBS": "nanomotor plus field vs PBS, tumor myeloid",
        "GSE275018_MNMvsPBS": "nanomotor Fe alone, tumor myeloid",
        "GSE349319_FAC200uMvsControl": "ferric ammonium citrate 200 \u00b5M, BV2",
        "GSE46983_Heme80uM_BMmac": "heme 80 \u00b5M, BM macrophages (pooled 6/24/72 h)", "GSE154250_LowdosevsControl": "coated Fe$_3$O$_4$ low, BV2",
        "GSE154250_HighdosevsControl": "coated Fe$_3$O$_4$ high, BV2", "GSE80695_IONP100ugmL_7d_MSC": "IONP 100 \u00b5g/mL, human MSC",
        "GSE15248_MNP_HeLa": "magnetite MNP, HeLa", "GSE13975_MGIO_fMSC": "MGIO, human fetal MSC",
        "GSE13975_Ferucarb_fMSC": "ferucarbotran, human fetal MSC"}
ADM = dict(zip(s6.contrast_id, s6.admissible.astype(bool))); ADM.update(dict(zip(s12.contrast_id, s12.admissible.astype(bool))))
PCT = dict(zip(s10.contrast_id, s10.pct_of_anchor)); PCT.update(dict(zip(s12.contrast_id, s12.pct_of_anchor)))
dat = sorted([(NAME[k], float(v), bool(ADM.get(k, False))) for k, v in PCT.items() if k in NAME], key=lambda z: z[1])
fig, ax = plt.subplots(figsize=(W * 0.84, 3.4))
for i, (n, v, a_) in enumerate(dat):
    ax.plot([0, v], [i, i], color=B_ if v < 0 else O_, lw=1.0, zorder=2)
    ax.scatter(v, i, s=38, c=(B_ if v < 0 else O_) if a_ else "white",
               edgecolor=B_ if v < 0 else O_, lw=1.0, zorder=3)
    ax.text(v + (1.6 if v >= 0 else -1.6), i, MN(v), va="center", ha="left" if v >= 0 else "right", fontsize=7)
ax.axvline(0, color="black", lw=.8); ax.set_yticks(range(len(dat)))
ax.set_yticklabels([d[0] for d in dat], fontsize=7); ax.set_xlim(-32, 40)
ax.set_xlabel("interferon (ISGF3) module shift, % of the LPS chemical anchor")
ax.set_title("Iron oxide and silica lower the interferon module;\nthe two largest positive values are not assessed", loc="left")
ax.legend(handles=[Line2D([], [], marker="o", ls="", color=B_, label="exposure confirmed and powered"),
                   Line2D([], [], marker="o", ls="", mfc="white", mec=B_, label="not assessed")],
          frameon=False, loc="lower right"); save(fig, 5)

# ---------- Figure 6: iron versus particle ----------
mg = set(s18.query("species == 'mouse'").gene)
x, y = s11.logFC_sil.values, s11.logFC_spio.values
sl = np.polyfit(x, y, 1)[0]; isg = s11.gene.isin(mg).values; lim = [-2.6, 2.6]
pc = [("single-walled CNT, human MDM", 58.907, 8.608), ("hollow carbon spheres, human MDM", 7.940, 1.187),
      ("graphene oxide, human MDM", -1.610, -0.200), ("ZnO, human MDM", -8.638, -0.998),
      ("amorphous silica 50 nm, mouse BMDM", -10.475, -7.144),
      ("amorphous silica 500 nm high, RAW264.7", -11.231, -3.075),
      ("amorphous silica 10 nm high, RAW264.7", -13.635, -3.467),
      ("SPIO iron oxide, mouse BMDM", -24.149, -8.567)]
fig, axs = plt.subplots(1, 2, figsize=(W * 0.86, 3.0), gridspec_kw=dict(width_ratios=[1, 1.3]))
ax = axs[0]
ax.scatter(x[~isg], y[~isg], s=3, c="#c9c9c9", zorder=2); ax.scatter(x[isg], y[isg], s=9, c=O_, zorder=3)
ax.plot(lim, lim, ls=":", lw=.8, color=GREY, zorder=1); ax.plot(lim, [sl * v for v in lim], color=B_, lw=1.2, zorder=4)
ax.set_xlim(lim); ax.set_ylim(lim); ax.axhline(0, lw=.6, color="#999"); ax.axvline(0, lw=.6, color="#999")
ax.set_xlabel("silica vs control, log$_2$ FC"); ax.set_ylabel("SPIO vs control, log$_2$ FC")
rho = spearmanr(x, y).statistic
ax.set_title(f"Iron scales a shared program\n($\\rho$ = {rho:.3f}, n = {len(s11):,})", loc="left", pad=14)
ax.legend(handles=[Line2D([], [], color=B_, lw=1.2, label=f"slope {sl:.2f}"),
                   Line2D([], [], ls=":", color=GREY, label="equal response"),
                   Line2D([], [], marker="o", ls="", color=O_, ms=4, label="ISGF3 genes")],
          frameon=False, loc="upper left")
ax = axs[1]
for i, (n, v, z) in enumerate(pc):
    ax.plot([0, v], [i, i], color=O_ if v > 0 else B_, lw=1.0)
    ax.scatter(v, i, s=38, c=(O_ if v > 0 else B_) if abs(z) > 2 else "white",
               edgecolor=O_ if v > 0 else B_, lw=1.0, zorder=3)
    ax.text(1.5 if v < 0 else v + 1.8, i, MN(v), va="center", ha="left", fontsize=7)
ax.axvline(0, color="black", lw=.8); ax.set_yticks(range(len(pc)))
ax.set_yticklabels([p[0] for p in pc], fontsize=7); ax.set_xlim(-30, 80); ax.set_ylim(-1.5, len(pc) - 0.4)
ax.set_xlabel("ISGF3 shift, % of LPS anchor")
ax.set_title("Suppression is shared with amorphous silica,\nbut is not a property of particles in general", loc="left", pad=14)
ax.legend(handles=[Line2D([], [], marker="o", ls="", color=B_, label="|z| > 2 against random sets"),
                   Line2D([], [], marker="o", ls="", mfc="white", mec=B_, label="not distinguishable from random")],
          frameon=False, loc="upper center", bbox_to_anchor=(0.5, -0.22))
for a, L in zip(axs, "AB"):
    a.text(-0.14, 1.16, L, transform=a.transAxes, fontweight="bold", fontsize=10, va="top")
fig.tight_layout(); save(fig, 6)

# ---------- Figure 7: LPS priming ----------
g = lambda c: float(s10.loc[s10.contrast_id == c, "pct_of_anchor"].iloc[0])
d7 = [("LPS alone\n(vs untreated)", g("GSE44294_LPSvsCON"), "#6e6e6e"),
      ("SPIO pretreatment,\nthen LPS", g("GSE44294_SPIO-LPSvsLPS"), B_),
      ("silica pretreatment,\nthen LPS", g("GSE44294_Silica-LPSvsLPS"), B_)]
fig, ax = plt.subplots(figsize=(W * 0.58, 2.9))
ax.bar(range(3), [v for _, v, _ in d7], color=[c for _, _, c in d7], width=.62)
for i, (_, v, _) in enumerate(d7): ax.text(i, v + (8 if v > 0 else -16), MN(v), ha="center", fontsize=8)
ax.axhline(0, color="black", lw=.8); ax.set_xticks(range(3))
ax.set_xticklabels([n for n, _, _ in d7], fontsize=7)
ax.set_ylabel("ISGF3 shift, % of LPS anchor"); ax.set_ylim(-42, 245)
ax.set_title("A particle pretreatment damps a subsequent LPS interferon response", loc="left"); save(fig, 7)

# ---------- Figure 8: heme time course ----------
s21 = T(21).set_index("module")
tp = [6, 24, 72]
fig, ax = plt.subplots(figsize=(W * 0.70, 3.0))
ax.axhline(0, color="black", lw=.8)
for mod, lab_, col in [("IFNA", "Hallmark IFN-alpha", "#b5b5b5"), ("IFNG", "Hallmark IFN-gamma", "#8a8a8a")]:
    r = s21.loc[mod]
    ax.plot(tp, [r.pct_6h, r.pct_24h, r.pct_72h], color=col, lw=1.0, ls="--", marker="o", ms=3, zorder=2)
    ax.text(74, r.pct_72h + (2.2 if mod == "IFNG" else -1.0), lab_, va="center", fontsize=6.5, color=col)
r = s21.loc["ISGF3"]
v = [r.pct_6h, r.pct_24h, r.pct_72h]; z = [r.z_6h, r.z_24h, r.z_72h]
ax.plot(tp, v, color=O_, lw=1.6, zorder=3)
for t_, vv, zz in zip(tp, v, z):
    col = O_ if vv > 0 else B_
    ax.scatter(t_, vv, s=46, c=col if abs(zz) > 2 else "white", edgecolor=col, lw=1.2, zorder=4)
    ax.text(t_ + 2.0, vv + (2.5 if vv > 0 else -4.5), f"{MN(vv)}\nz = {zz:+.1f}".replace("-", "\u2212"), fontsize=7)
ax.axhline(r.pct_pooled, ls=":", lw=.9, color=GREY)
ax.text(40, r.pct_pooled + 1.6, f"heme pooled over 6/24/72 h: {MN(r.pct_pooled)}", fontsize=6.5, color=GREY,
        bbox=dict(fc="white", ec="none", pad=0.5))
sp, si = PCT["GSE44294_SPIOvsCON"], PCT["GSE44294_SilicavsCON"]
ax.scatter([24], [sp], marker="s", s=44, c=B_, edgecolor="black", lw=.7, zorder=5)
ax.text(26.5, sp, f"SPIO particle, 24 h: {MN(sp)}", fontsize=7, va="center")
ax.scatter([24], [si], marker="s", s=34, c="white", edgecolor=B_, lw=1.0, zorder=5)
ax.text(26.5, si + 1.2, f"silica, no iron, 24 h: {MN(si)}", fontsize=6.5, va="bottom", color=B_)
ax.set_xticks(tp); ax.set_xticklabels(["6 h", "24 h", "72 h"]); ax.set_xlim(0, 92); ax.set_ylim(-31, 42)
ax.set_xlabel("time after heme (80 \u00b5M) in GM-CSF bone-marrow macrophages")
ax.set_ylabel("ISGF3 shift, % of LPS anchor")
ax.set_title("Soluble heme induces the interferon module early and suppresses it late;\n"
             f"at 24 h it reaches {abs(r.pct_24h / sp) * 100:.0f}% of the particle's suppression", loc="left")
ax.legend(handles=[Line2D([], [], marker="o", ls="-", color=O_, label="heme, ISGF3 (1 array per arm per timepoint)"),
                   Line2D([], [], marker="s", ls="", mfc=B_, mec="black", label="SPIO, ISGF3 (3 per arm)")],
          frameon=False, loc="upper center", bbox_to_anchor=(0.5, -0.2), ncol=2)
save(fig, 8)

# ---------- Figure 9: ISGF3 genes, SPIO versus soluble iron ----------
s17 = T(17)
w = s17.pivot_table(index="gene", columns="contrast", values="logFC")[["SPIO", "FAC"]].dropna()
opp = np.sign(w.SPIO) * np.sign(w.FAC) < 0; rho9 = spearmanr(w.SPIO, w.FAC).statistic
fig, ax = plt.subplots(figsize=(W * 0.62, 3.1))
ax.scatter(w.SPIO[~opp], w.FAC[~opp], s=16, c="#bdbdbd", zorder=2)
ax.scatter(w.SPIO[opp], w.FAC[opp], s=20, c=O_, zorder=3)
ax.plot([-2.2, 6.8], [-2.2, 6.8], ls=":", lw=.8, color=GREY, zorder=1)
for gn in w.FAC.nlargest(5).index:
    ax.annotate(gn, (w.SPIO[gn], w.FAC[gn]), xytext=(w.SPIO[gn] + 0.5, w.FAC[gn] + 0.2),
                fontsize=7, style="italic", arrowprops=dict(arrowstyle="-", lw=.5, color=GREY))
ax.axhline(0, lw=.6, color="#999"); ax.axvline(0, lw=.6, color="#999")
ax.set_xlim(-2.2, 6.8); ax.set_ylim(-2.4, 7.2)
ax.set_xlabel("SPIO particle in BMDM, log$_2$ FC"); ax.set_ylabel("soluble ferric iron in BV2, log$_2$ FC")
ax.set_title("The two iron forms move different interferon genes\n"
             f"($\\rho$ = {rho9:.2f}, n = {len(w)}; {int(opp.sum())} genes move in opposite directions)", loc="left")
ax.legend(handles=[Line2D([], [], marker="o", ls="", color=O_, ms=4, label="opposite directions"),
                   Line2D([], [], marker="o", ls="", color="#bdbdbd", ms=4, label="same direction")],
          frameon=False, loc="lower right"); save(fig, 9)

# ---------- Figure 10: amplitude versus sign ----------
amp = {"SPIO": ("GSE44294_SPIOvsCON", "SPIO"), "Silica": ("GSE44294_SilicavsCON", "silica"),
       "SPIO_LPS": ("GSE44294_SPIO-LPSvsLPS", "SPIO + LPS"), "Silica_LPS": ("GSE44294_Silica-LPSvsLPS", "silica + LPS"),
       "FAC": ("GSE349319_FAC200uMvsControl", "soluble Fe"), "Heme": ("GSE46983_Heme80uM_BMmac", "heme"),
       "MNM": ("GSE275018_MNMvsPBS", "nanomotor Fe"), "RMF": ("GSE275018_RMFvsMNM", "rotating field")}
nde_map = dict(zip(T(7).contrast_id, T(7).nDE)); nde_map.update(dict(zip(s12.contrast_id, s12.nDE)))
off = {"SPIO": (-0.30, -3.4), "Silica": (-0.55, 3.4), "SPIO_LPS": (0.34, -3.0), "Silica_LPS": (-0.62, 1.6),
       "FAC": (-0.26, 2.2), "Heme": (-0.40, 2.6), "MNM": (0.34, 2.2), "RMF": (0.10, -4.2)}
fig, ax = plt.subplots(figsize=(W * 0.64, 3.1))
for k, (cid, nm) in amp.items():
    v = PCT[cid]; xx = max(nde_map.get(cid, 0.5), 0.5); dx, dy = off[k]
    ax.scatter(xx, v, s=42, c=O_ if v > 0 else B_, zorder=3)
    ax.annotate(nm, (xx, v), xytext=(xx * (10 ** dx), v + dy), ha="center", fontsize=7.5,
                arrowprops=dict(arrowstyle="-", lw=.5, color=GREY))
ax.axhline(0, color="black", lw=.8); ax.set_xscale("symlog", linthresh=1)
ax.set_xlabel("transcriptional amplitude (genes at FDR < 0.05)")
ax.set_ylabel("ISGF3 shift, % of LPS anchor"); ax.set_ylim(-34, 21); ax.set_xlim(-0.4, 4e4)
ax.set_title("Amplitude does not predict the sign:\ntwo 5k-gene responses sit at opposite extremes", loc="left")
save(fig, 10)
print(f"wrote 10 figures to {OUT}/")
```
