## Supplementary material for "An iron oxide nanoparticle reprograms a macrophage through a particle program that iron amplifies": 05_heme_timepoints.py

```
"""Table S21. GSE46983 heme contrast: unpack the stratified average into its three timepoints.
Reimplements singscore simpleScore(centerScore=TRUE, up-set only) in numpy so the
pooled value can be checked against the shipped TableS19 before trusting the strata.

Usage:  python 05_heme_timepoints.py [output.csv]
Inputs are read from code/in/ (genesets.csv, soluble/GSE46983 matrix, soluble/GPL6246 annotation)
and the panel definitions from ../TableS4_panels.csv. Default output: code/out/TableS21_recomputed.csv
"""
import gzip, os, sys, numpy as np, pandas as pd

HERE = os.path.dirname(os.path.abspath(__file__))
IN, SUB = os.path.join(HERE, "in"), os.path.dirname(HERE)
ANCHOR_M = 0.12455
RNG = np.random.default_rng(1)

gs = pd.read_csv(f"{IN}/genesets.csv")
getset = lambda n: gs[gs.set == n].iloc[0].genes.split(";")

ann = pd.read_csv(f"{IN}/soluble/GPL6246_annot.tsv", sep="\t", dtype=str)
ann.columns = ["probe", "symbol"] + list(ann.columns[2:])
ann = ann[ann.symbol.notna() & (ann.symbol != "")]
raw = pd.read_csv(gzip.open(f"{IN}/soluble/GSE46983_series_matrix.txt.gz", "rt",
                            errors="replace"), sep="\t", comment="!", index_col=0)
raw.index = raw.index.astype(str).map(dict(zip(ann.probe, ann.symbol)))
raw = raw[raw.index.notna()]
raw = raw.loc[raw.mean(axis=1).sort_values(ascending=False).index]
E = raw[~raw.index.duplicated()]                      # prep_expr: keep highest-mean probe
R = E.rank(axis=0, method="min").values               # rankGenes(ties.method="min")
IDX = {g: i for i, g in enumerate(E.index)}
N = len(E)

HEME, VEH, TP = [0, 2, 4], [1, 3, 5], ["6 h", "24 h", "72 h"]

def score(rows):
    n = len(rows)
    return (R[rows].mean(axis=0) - (n + 1) / 2) / (N - n) - 0.5

def deltas(rows):
    s = score(rows)
    return np.array([s[h] - s[v] for h, v in zip(HEME, VEH)])

def zrand(rows, observed, nrand=1000):
    n = len(rows)
    null = np.array([deltas(RNG.choice(N, n, replace=False)) for _ in range(nrand)])
    return (observed - null.mean(axis=0)) / null.std(axis=0, ddof=1), null

print(f"matrix {E.shape[0]} symbols x {E.shape[1]} arrays\n")
print(f"{'module':8s} {'n':>4s} " + " ".join(f"{t:>18s}" for t in TP) +
      f" {'pooled':>10s} {'shipped':>9s} {'MDE':>7s}")
SHIP = {"ISGF3": 0.884705, "IFNA": 8.36, "IFNG": 17.4}
out = []
for nm, key in [("ISGF3", "ISG_ISGF3_m"), ("IFNA", "ISG_IFNA_m"), ("IFNG", "ISG_IFNG_m")]:
    rows = [IDX[g] for g in getset(key) if g in IDX]
    d = deltas(rows)
    z, null = zrand(rows, d)
    pooled = d.mean()
    pooled_z = (pooled - null.mean(axis=1).mean()) / null.mean(axis=1).std(ddof=1)
    # minimum detectable shift at |z| = 2, from SD_null = |delta / z|.
    # Reported per timepoint as well as pooled: a per-timepoint claim cannot be
    # defended with the pooled figure, whose null is narrower by averaging.
    mde = 2 * abs(100 * pooled / ANCHOR_M / pooled_z)
    mde_tp = [2 * abs(100 * d[i] / ANCHOR_M / z[i]) for i in range(3)]
    cells = " ".join(f"{100*x/ANCHOR_M:>+8.1f}% (z{zz:>+5.1f})" for x, zz in zip(d, z))
    print(f"{nm:8s} {len(rows):4d} {cells} {100*pooled/ANCHOR_M:>+9.1f}% "
          f"{SHIP[nm]:>+8.1f}% {mde:>6.1f}%")
    out.append(dict(module=nm, n_genes=len(rows),
                    pct_6h=100*d[0]/ANCHOR_M, z_6h=z[0],
                    pct_24h=100*d[1]/ANCHOR_M, z_24h=z[1],
                    pct_72h=100*d[2]/ANCHOR_M, z_72h=z[2],
                    pct_pooled=100*pooled/ANCHOR_M, z_pooled=pooled_z,
                    pct_shipped=SHIP[nm], MDE_pooled_pct_anchor=mde,
                    MDE_6h=mde_tp[0], MDE_24h=mde_tp[1], MDE_72h=mde_tp[2]))

df = pd.DataFrame(out)
os.makedirs(os.path.join(HERE, "out"), exist_ok=True)
OUTF = sys.argv[1] if len(sys.argv) > 1 else os.path.join(HERE, "out", "TableS21_recomputed.csv")
df.round(4).to_csv(OUTF, index=False)
ref = pd.read_csv(os.path.join(SUB, "TableS21_heme_timepoint_decomposition.csv"))
num = [c for c in ref.columns if c != "module"]
print(f"\nwrote {OUTF}; max abs difference from shipped Table S21: "
      f"{(df.round(4)[num].values - ref[num].values).__abs__().max():.4f}")

print("\nPanel E, heme - vehicle log2FC per timepoint (exposure held throughout?)")
pan = pd.read_csv(f"{SUB}/TableS4_panels.csv")
for _, r in pan[pan.panel == "E"].iterrows():
    g = r.gene_mouse
    if g in IDX:
        v = E.loc[g].values
        print(f"  {g:8s} expected {r.direction:+d}   " +
              "   ".join(f"{t} {v[h]-v[vv]:+7.3f}" for t, h, vv in zip(TP, HEME, VEH)))

print("\nPanel Z1/Z2, heme - vehicle log2FC per timepoint (n=1 per arm: no p-value possible)")
for _, r in pan[pan.panel.isin(["Z1", "Z2"])].drop_duplicates("gene_mouse").iterrows():
    g = r.gene_mouse
    if g in IDX:
        v = E.loc[g].values
        print(f"  {g:8s} claimed  {r.direction:+d}   " +
              "   ".join(f"{t} {v[h]-v[vv]:+7.3f}" for t, h, vv in zip(TP, HEME, VEH)))
```
