## Supplementary material for "An iron oxide nanoparticle reprograms a macrophage through a particle program that iron amplifies": test_check_manuscript.py

```
#!/usr/bin/env python3
"""Fault injection tests for check_manuscript.py. Run from Fe/submission/.

A checker nobody checks is not a safeguard. Each case mutates a copy of
Fe_sub.md and asserts that the intended check fires, so a refactor that
silently stops detecting something fails here instead of in a manuscript.
A case passes only when the named tag appears on an ERROR line, exit is 1,
and nothing was written to stderr: a crash also makes exit 1, and that must
not read as a catch.
"""
import glob, os, shutil, subprocess, sys, tempfile

HERE = os.path.dirname(os.path.abspath(__file__))
CASES = [
    ("R3 author named, wrong number", "R3",
     "a sensitive\nreporter of endotoxin (29).", "a sensitive\nreporter of endotoxin (15)."),
    ("R4 accession attributed to wrong entry", "R4",
     "GSE44294 (29) exposed mouse primary bone-marrow", "GSE44294 (15) exposed mouse primary bone-marrow"),
    ("F3 declared panel never cited", "F3",
     "want of power (Figure 1C).", "want of power."),
    ("F2 figures out of first-mention order", "F2",
     "(Figure 2). The nine", "(Figure 9). The nine"),
    ("R2 entry left uncited", "R2",
     "We searched GEO (13)", "We searched GEO (40)"),
    ("W1 em dash in body", "W1",
     "The response is not the one described.", "The response is not \u2014 the one described."),
    ("W1 defensive writing", "W1",
     "The suppression is partly located.", "The suppression is partly located. This is worth stating."),
    ("W1 British spelling", "W1",
     "is not a floor effect or an artifact", "is not a floor effect or an artefact"),
    ("N2 inline table drifts from CSV", "N2",
     "| *Hmox1* | up | **+1.161**", "| *Hmox1* | up | **+1.661**"),
    ("X1 edit residue", "X1",
     "## 4 Discussion", "## 4 Discussion\\nstray"),
    ("R1 malformed reference entry", "R1",
     "doi: 10.1038/483531a", "doi:"),
]

def run(folder):
    return subprocess.run([sys.executable, "check_manuscript.py"],
                          cwd=folder, capture_output=True, text=True)

def main():
    base = open(os.path.join(HERE, "Fe_sub.md"), encoding="utf-8").read()
    clean = run(HERE)
    print(f"clean manuscript: exit {clean.returncode}")
    failures = 0 if clean.returncode == 0 and not clean.stderr else 1
    if failures:
        print("  FAIL the unmodified manuscript does not pass its own checks")
        print(clean.stdout[-800:], clean.stderr[:400])

    for name, tag, old, new in CASES:
        if base.count(old) < 1:
            print(f"  SKIP {name}: anchor text no longer present"); failures += 1; continue
        with tempfile.TemporaryDirectory() as td:
            for f in glob.glob(os.path.join(HERE, "Table*.csv")):
                shutil.copy(f, td)
            shutil.copy(os.path.join(HERE, "check_manuscript.py"), td)
            with open(os.path.join(td, "Fe_sub.md"), "w", encoding="utf-8") as fh:
                fh.write(base.replace(old, new, 1))
            r = run(td)
            hit = [l for l in r.stdout.splitlines()
                   if l.startswith("ERROR") and f"[{tag}]" in l]
            ok = r.returncode == 1 and hit and not r.stderr
            failures += 0 if ok else 1
            print(f"  {'PASS' if ok else 'FAIL'} {name}"
                  + ("" if ok else f"  (exit {r.returncode}, stderr {r.stderr.strip()[:60]})"))
    print(f"\n{len(CASES) + 1 - failures}/{len(CASES) + 1} checks behave as intended")
    return 1 if failures else 0

if __name__ == "__main__":
    sys.exit(main())
```
