## Supplementary material for "An iron oxide nanoparticle reprograms a macrophage through a particle program that iron amplifies": Supplementary.docx

**Contents**

| **Item** | **File** | **Description** |
| --- | --- | --- |
| S1 | TableS1_Fe_GEO_scan_inventory.csv | Triage of all 134 screened GEO/ArrayExpress series |
| S2 | TableS2_Fe_GEO_scan_shortlist.csv | Shortlisted series with design, dose, timepoint and matrix availability |
| S3 | TableS3_Fe_search_log.json | Every query string with per-query hit counts, GEO and ArrayExpress |
| S4 | TableS4_panels.csv | Gene panel definitions (E, Z1, Z2, Z3) with expected directions and sources |
| S5 | TableS5_panel_coverage.csv | Per-platform measurability of each panel gene |
| S6 | TableS6_Fe_admissibility_final.csv | Admissibility verdict per contrast (E1, E2, routes used) |
| S7 | TableS7_de_summary.csv | Differential-expression counts with method, sample sizes and filtered background size |
| S8 | TableS8_panelE_per_gene.csv | Panel E per-gene logFC, p and FDR for every contrast |
| S9 | TableS9_panelZ_per_gene.csv | Panel Z1/Z2 and Z3 pathway-gene logFC, p and FDR for all 11 scored contrasts (data behind Figure 4) |
| S10 | TableS10_panelZ3_ISGF3_module.csv | ISGF3 module shift, random-set z and percentage of anchor, including the GSE44294 LPS internal scale (data behind Figures 5 and 7) |
| S11 | TableS11_axis2_spio_vs_silica.csv | Gene-level SPIO versus silica logFC (5,203 genes significant in either arm) |
| S12 | TableS12_breadth_results.csv | Breadth layer: additional iron exposures and non-myeloid cells (includes the soluble ferric ammonium citrate contrast GSE349319 and the heme contrast GSE46983) |
| S13 | TableS13_heme_panel_genes.csv | Soluble heme contrast (GSE46983), per-gene panel results |
| S14 | TableS14_nonfe_particles.csv | Non-iron particle contrasts: silica dose series, carbon materials, ZnO |
| S15 | TableS15_GSE110947_result.csv | Human monocytes plus hemin: gate failure detail (not assessed) |
| S16 | TableS16_Fe_master_evidence.csv | Evidence table for the 22 iron and particle-control contrasts in the core and breadth layers, with gate decision (7 admissible), plus the five excluded series entries. The non-iron comparators are in S14, GSE110947 in S15 and the LPS internal scale in S10 |
| S17 | TableS17_ISGF3_gene_level.csv | ISGF3 module genes per contrast, log2 fold change and FDR (data behind Figure 9) |
| S18 | TableS18_ISGF3_module_genes.csv | The ISGF3-specific module gene list, 118 mouse and 82 human symbols (Platanitis et al. Supplementary Data 1) |
| S19 | TableS19_module_robustness.csv | The six admissible mouse contrasts rescored on three interferon module definitions, with random-set z and a 2,000-resample interval over each module's gene list (resampled with replacement and deduplicated; it does not cover replicate variation). The human HeLa contrast was not rescored |
| S20 | TableS20_minimum_detectable_effect.csv | Minimum module shift that would have cleared \|z\| = 2 for each contrast that failed the exposure gate |
| S21 | TableS21_heme_timepoint_decomposition.csv | GSE46983 heme contrast split into its 6, 24 and 72 h timepoints (one array per arm each) on three interferon module definitions, with random-set z, the pooled value and the minimum detectable shift (data behind Figure 8) |
| D1 | DocD1_Fe_prespecified_falsifiability.md | Pre-specification with dated amendment, fixed before any matrix was scored |
| D2 | DocD2_Fe_admissibility_verdict.md | Admissibility verdict, published before any Panel Z value was computed |
| D3 | DocD3_Fe_regate.md | Re-gate decision after the admissibility round |
| D4 | DocD4_Fe_GEO_scan_gate_report.md | Screen and gate report |
| D5 | DocD5_Fe_port_verification.md | Scoring-library port verification against the archived prior study |
| Code | code/ | Scoring library, second-axis analysis, module-robustness run, heme timepoint decomposition and figure script, with a README mapping each to the section it produces |

Data tables are supplied as comma-separated files so that every value stays machine-readable; this document carries their descriptions and the narrative documents in full.

**Supplementary Document D1**

**Pre-specified falsifiability criteria — Fe (does iron loading alone reprogram macrophages?)**

**Frozen 2026-11-02, before any expression matrix was downloaded or scored.** No gene panel, direction, threshold or decision rule below may be altered after the first contrast is scored. Any later change is recorded as an amendment with its date and reason, and the pre-amendment result is reported alongside.

**1. Why this document exists**

The Fe question has already been answered once, for one instance. In the magnetomechanical meta-analysis (M, §3.7) a three-arm in-vivo design (GSE275018; 94,218 cells, 18,244 myeloid cells pseudobulked) separated particle from field: iron loading alone (nanomotor vs PBS) gave an ISGF3 module shift of -0.0051 with **zero genes at FDR < 0.05**, while the rotating field on top of loading gave -0.0222 with 780 DE genes and the combined contrast -0.0268 with 1,176 DE genes.

That is a single dataset, a single module definition, and a single dose. Two weaknesses must be fixed before the observation can be generalised, and this document fixes them in advance:

1. **Zero DE genes at n = 3 vs 3 is not evidence of absence.** The same rescoring (M, §3.9)

placed the iron-only arm at a random-set z of -2.17 on the interferon module — not at zero. A null claim therefore requires a demonstration that the contrast *could* have detected the published effect. Section 4 makes that a gating condition rather than a caveat.

2. **A null is only interpretable if the exposure happened.** A dataset in which iron never

reached the cytosol will return no transcriptional change for a reason that has nothing to do with the biology under test. Section 3 therefore requires an independent, iron-specific positive control before any contrast is allowed to contribute to a null.

**2. The published claims being tested (Panel Z)**

These are the specific gene-level assertions in the literature. They were read from the primary full texts, not from review summaries. If iron loading alone is inert, these genes should **not** be recovered; if iron loading alone is instructive, they should.

**Panel Z1 — Zanganeh et al. 2016, *Nature Nanotechnology* 11:986-994 (PMID 27668795)**

Design in the source: RAW264.7 macrophages co-cultured with MMTV-PyMT mammary carcinoma cells in a transwell system for 24 h, with or without ferumoxytol; macrophages then isolated and assayed by quantitative RT-PCR. Working concentration 3 mg Fe mL-1 in vitro (stated as equivalent to the local in-vivo dose of 2.73 mg Fe mL-1 and to the plasma concentration after intravenous 5-10 mg kg-1 in rodents); in-vivo local doses 2.73 and 8.37 mg Fe mL-1; intravenous 10 mg Fe kg-1.

| **Gene (mouse / human)** | **Published direction** |
| --- | --- |
| Tnf / TNF | up |
| Cd86 / CD86 | up |
| Mrc1 / MRC1 (CD206) | down |
| Il10 / IL10 | down |

**Scope limitation, recorded now so it cannot be quietly forgotten:** the transcriptional claim in this paper rests on four genes measured by qRT-PCR in a *co-culture with cancer cells*, not on iron-only exposure of macrophages, and not on a transcriptome. Recovering or failing to recover Panel Z1 in an iron-only design is therefore a test of the claim as it is generally cited, not of the experiment as it was performed. This distinction is stated in the manuscript.

**Panel Z2 — Korangath et al. 2024, *ACS Nano* (PMID 38564478, doi 10.1021/acsnano.3c12064)**

Design in the source: RAW264.7 macrophages exposed to starch-coated iron oxide nanoparticles ("BP") for 24 h, in normal medium and in LPS + IFN-gamma medium; quantitative RT-PCR.

| **Gene** | **Published direction** |
| --- | --- |
| Nos2 (iNOS) | up |
| Tnf | up |
| Arg1 | down |

**Panel Z3 — Korangath et al. 2024, in-vivo pathway claim**

A single intravenous injection of 5 mg Fe per mouse is reported to activate TLR signalling via TRIF and IRF3, culminating in a type I interferon response (top enriched pathways: Toll-like receptor, NOD-like receptor, JAK-STAT, TNF, PI3K-AKT; p-IRF3 raised by immunohistochemistry).

Readout: Ticam1, Tlr3, Irf3, Ifnb1, plus **the ISGF3 module used in M** (Platanitis et al. 2019, *Nat Commun* 10:2921, Supplementary Data 1; ISGF3-occupied promoters that are not occupied by STAT2-IRF9 or STAT1 homodimers). Using M's own module here is deliberate: it makes the Fe result directly commensurable with M §3.7 rather than a parallel analysis with a different ruler.

> **Amendment, 2026-11-04 (before any matrix was scored; no result predates it).** The line > above originally read "mouse BMDM ChIP, IFN-beta arm, 359 genes". That conflated two > different numbers in the source. 359 is the count of ISGF3-occupied promoters in Platanitis's > IFN-beta arm; the mutually-exclusive ISGF3-specific set, after removing STAT2-IRF9 and STAT1 > homodimer promoters and mapping to gene symbols, is **118 genes in mouse and 82 in human** > (M §2.3). Fe uses the 118/82 module, byte-identical to the set in M's own > genesets.csv, because commensurability with §3.7 is the entire point of Panel Z3. No > criterion, direction or threshold changes.

**Panel Z4 — Laskar et al. 2013, *BBRC* 441:737-742 (PMID 24184477), secondary**

SPION primes THP-1-derived M2 macrophages towards M1-like (CD86-high, TNF-alpha-positive). Full text is closed access; only the title-and-abstract level claim is available, so this panel is reported as supporting context and is **not** part of the primary decision rule.

**3. The exposure positive control (Panel E)**

Iron entering the labile cytosolic pool is read out by the IRP/IRE system and by heme oxygenase, independently of any polarisation program. If none of these genes move, the dataset does not test the hypothesis.

| **Gene (mouse / human)** | **Direction under iron loading** | **Mechanism** |
| --- | --- | --- |
| Fth1 / FTH1 | up | IRE in 5'UTR, translational de-repression + transcription |
| Ftl1 / FTL | up | IRE in 5'UTR |
| Slc40a1 / SLC40A1 (ferroportin) | up | IRE in 5'UTR |
| Tfrc / TFRC | down | IREs in 3'UTR, transcript destabilised when iron is replete |
| Hmox1 / HMOX1 | up | oxidative/heme stress response to labile iron |
| Ncoa4 / NCOA4 | down | ferritinophagy receptor, degraded when iron is replete |

**Panel E is a gate, not a result.** It is scored first, and its outcome decides whether the contrast is allowed to contribute to the primary analysis at all.

**4. Decision rule**

Scored per contrast, on the same pipeline for every dataset: limma for arrays, DESeq2 for sequencing, FDR < 0.05 (Benjamini-Hochberg); module scores by singscore with a null of 1,000 size-matched random gene sets, reported as z_rand, exactly as in M.

**Admissibility (both conditions required):**

**E1.** At least 3 of the 6 Panel E genes move in the iron-loading direction at nominal

p < 0.05, *or* the Panel E module z_rand exceeds +2 in the loading direction.

**E2.** The contrast detects at least 100 genes at FDR < 0.05 anywhere in the transcriptome,

*or* a formal minimum-detectable-effect calculation shows it could resolve an effect the size of the Panel Z claim.

A contrast failing E1 or E2 is reported as **not assessed** and is excluded from every pooled statement. It is never counted as a null. This rule applies to GSE275018's own iron-only arm, which must clear E1 and E2 before M §3.7 may be restated as a generalisable finding.

**Primary outcome, for admissible contrasts:**

| **Panel E** | **Panel Z** | **Reading** |
| --- | --- | --- |
| moves | does not move | Iron entered the cell and did not reprogram it. **Supports the Fe thesis.** |
| moves | moves | The published claim is recovered. **The Fe thesis fails** at this dose and context and the project converts to a dose-response question or is abandoned. |
| does not move | does not move | Exposure unverified. Uninformative; excluded (see E1). |
| does not move | moves | Internal contradiction. Inspect for a confound — coating chemistry, endotoxin contamination, co-treatment — before interpreting. |

"Panel Z moves" is defined as: at least 3 of 4 (Z1) or 3 of 3 (Z2) genes in the published direction at nominal p < 0.05, one-sided exact binomial p < 0.05 across the panel, **or** the Z3 ISGF3 module z_rand exceeding +2.

**5. The second falsifiable axis: iron versus particle**

Two independent lines already dissociate iron content from the reported effect, and both can be tested rather than assumed.

**Korangath et al. 2024 state it themselves.** Neither starch-coated polystyrene nanoparticles

lacking iron (micromer) nor an iron-containing dextran-coated parenteral iron replacement agent (INFeD) reproduced the antitumour effect. The paper's own controls therefore report that iron content is neither necessary in the coating-matched comparison nor sufficient in the iron-matched one.

**GSE44294 contains the matched in-vitro design.** Mouse primary bone-marrow macrophages,

3 replicates per arm, six arms: untreated, LPS, silica, silica + LPS, SPIO, SPIO + LPS. The silica arm is a non-iron particle control on the same cells and platform.

**Pre-specified prediction.** If the transcriptional response to iron oxide nanoparticles is a generic particulate/phagocytic response rather than an iron response, then in GSE44294 the SPIO vs control and silica vs control contrasts will be positively correlated across the transcriptome (Spearman rho > 0.5 on the log fold changes of genes significant in either arm), and the SPIO-specific residual will not recover Panel Z. If iron is instructive, SPIO will carry a Panel-Z-concordant component that silica does not.

**6. What would kill the project**

Stated now so the two-week gate has a real exit:

**GSE261778** (Korangath 2024, in vivo, PBS-controlled, magnetically sorted

nanoparticle-associated cells) recovers Panel Z3 at FDR < 0.05 with Panel E confirming exposure. The strongest public dataset would then be reporting the opposite of M §3.7 on the same module, and the Fe thesis would be a single-dataset artefact.

**GSE44294** recovers Panel Z1 or Z2 in the SPIO vs control contrast with silica failing to.

Iron-specific reprogramming would be demonstrated in primary macrophages.

Either outcome ends the project at the two-week gate rather than at submission.

**7. Open parameter requiring a decision before scoring**

M carries two ISGF3 anchors that its own text declares non-interchangeable: a published anchor (mouse 0.1245) used in §3.2-3.8 and a reconstructed anchor (0.2057) used in §3.9. Fe will recompute every matrix on one pipeline, so the **reconstructed anchor is the correct scale** and will be used throughout. Fe percentages are therefore not comparable to the percentages in M §3.2-3.8, and the manuscript will say so in the Methods rather than in a footnote.

**Supplementary Document D2**

**Fe — admissibility verdict (Panel E and the power gate)**

**Issued 2026-11-04, before any Panel Z result was computed or inspected.** The pre-specification requires the admissibility decision to be fixed and published first, so that no contrast can be admitted or excluded on the basis of whether it gives the answer we want. Panel Z had not been scored when this document was written.

Criteria, unchanged from Fe_prespecified_falsifiability.md:

**E1** — at least 3 of the 6 Panel E genes move in the iron-loading direction at nominal

p < 0.05, **or** the Panel E module z against 1,000 size-matched random gene sets exceeds +2.

**E2** — at least 100 genes at FDR < 0.05 anywhere in the transcriptome.

Both required. A contrast failing either is **not assessed** and never counts as a null.

Where a platform does not carry a Panel E gene the denominator is reduced and stated. The Affymetrix Mouse 430A 2.0 array used by GSE44294 lacks Ftl1, so E1 is judged on 5 genes there.

**1. Verdict**

| **Contrast** | **Role** | **Panel E** | **DE at FDR<0.05** | **Verdict** |
| --- | --- | --- | --- | --- |
| GSE275018_RMFvsMNM | field arm (iron in both arms) | 3/6 genes | 1232 | ADMISSIBLE |
| GSE275018_RMFvsPBS | field arm (iron in both arms) | 3/6 genes | 1423 | ADMISSIBLE |
| GSE44294_SPIO-LPSvsLPS | iron exposure arm | 2/5 genes, z=4.11 | 3865 | ADMISSIBLE |
| GSE44294_SPIOvsCON | iron exposure arm | 3/5 genes | 5023 | ADMISSIBLE |
| GSE261778_BM_BPvsPBS | iron exposure arm | 0/6 genes | 4 | NOT ASSESSED |
| GSE261778_LIVER_BPvsPBS | iron exposure arm | 0/6 genes | 33 | NOT ASSESSED |
| GSE261778_LN_BPvsPBS | iron exposure arm | 0/6 genes | 11 | NOT ASSESSED |
| GSE261778_LUNG_BPvsPBS | iron exposure arm | 0/6 genes | 0 | NOT ASSESSED |
| GSE261778_SPLEEN_BPvsPBS | iron exposure arm | 0/6 genes | 0 | NOT ASSESSED |
| GSE261778_TUMOR_BPvsPBS | iron exposure arm | 0/6 genes | 173 | NOT ASSESSED |
| GSE275018_MNMvsPBS | iron exposure arm | 1/6 genes | 0 | NOT ASSESSED |
| GSE44294_Silica-LPSvsLPS | non-iron particle control | 2/5 genes | 452 | control arm (E1 negative as designed) |
| GSE44294_SilicavsCON | non-iron particle control | 0/5 genes | 886 | control arm (E1 negative as designed) |

**Two contrasts are admissible as iron exposures, and both come from GSE44294.** Two further admissible contrasts are the GSE275018 field arms, which carry iron in both arms and therefore test the rotating field rather than iron; they are retained as internal references, not as iron contrasts.

**2. The adversary dataset cannot be assessed**

Every one of the six GSE261778 organ contrasts fails both gates. Panel E returns **zero** hits in all six, and five of six fall below 100 DE genes (bone marrow 4, lymph node 11, liver 33, lung 0, spleen 0, tumour 173). A single intravenous dose of 5 mg Fe per mouse leaves no detectable iron-handling response in whole-organ RNA seven days later.

The obvious objection is dilution: whole organ, with iron-laden myeloid cells a small minority. That objection is testable in this dataset, because it also contains magnetically sorted nanoparticle-associated cells. Contrasting those against whole tissue within the treated arm, stratified by organ (n = 12 vs 12 across bone marrow, liver, spleen and tumour), gives **7,285 genes at FDR < 0.05** — an enormous separation — but Panel E still returns only 2 of 6, and the two strongest iron genes move the **wrong way**:

| **Gene** | **Expected under iron loading** | **Observed logFC** | **FDR** |
| --- | --- | --- | --- |
| Slc40a1 | up | **-0.977** | 2.0e-4 |
| Tfrc | down | **+0.603** | 0.058 |
| Fth1 | up | +0.170 | 0.63 |
| Ftl1 | up | -0.161 | 0.29 |
| Hmox1 | up | +0.684 | 0.044 |
| Ncoa4 | down | -0.510 | 8.3e-3 |

A 7,285-gene separation with ferroportin down and transferrin receptor up is the signature of a different cell population, not of iron loading. Magnetic sorting enriches phagocytes; that is what this contrast measures. So the failure in GSE261778 is not dilution, and it is not low power in the ordinary sense. The dataset contains no iron-loading transcriptional signature anywhere, in any fraction.

**Consequence for the pre-registered kill condition.** That condition required GSE261778 to recover Panel Z3 *with Panel E confirming exposure*. Panel E does not confirm exposure, so the condition cannot fire, and equally the adversary's claim cannot be tested on its own deposited data. Whatever Panel Z3 shows in GSE261778 will be reported as not assessed. This is recorded now, before those numbers were looked at, precisely so it cannot be read as a convenient exclusion afterwards.

**3. The exposure control behaves as a control should**

In GSE44294 the same panel cleanly separates the iron arm from the non-iron particle arm on the same cells, same platform, same three replicates:

| **Gene** | **Expected** | **SPIO vs CON logFC (FDR)** | **Silica vs CON logFC (FDR)** |
| --- | --- | --- | --- |
| Hmox1 | up | **+1.161** (2.7e-11) | +0.032 (0.82) |
| Slc40a1 | up | **+0.973** (3.0e-12) | -0.208 (0.029) |
| Fth1 | up | **+0.101** (1.1e-3) | +0.018 (0.72) |
| Tfrc | down | +0.640 (5.0e-10) | -0.003 (0.98) |
| Ncoa4 | down | +0.354 (4.0e-7) | +0.160 (0.021) |

Silica produces 886 DE genes and no iron-handling response. SPIO produces 5,023 and a strong one. Panel E is therefore reading iron, not particles — which is the property the gate needed and was not guaranteed in advance.

Two Panel E genes move against expectation in the iron arm (Tfrc up, Ncoa4 up). Both are IRP/IRE readouts of the labile pool; the ferritin, ferroportin and heme-oxygenase limbs all move with loading. This is noted as an unresolved feature of the response rather than explained away, and it is why E1 was written as 3 of 6 rather than as unanimity.

**4. What the project now rests on**

The corpus admits **one clean iron-only contrast**: GSE44294 SPIO vs CON, mouse primary bone-marrow macrophages, 25 ug/mL 33 nm SPIO for 24 h, three replicates per arm, with a matched silica particle control. A second admissible contrast, SPIO-LPS vs LPS, asks whether iron pre-loading alters a subsequent LPS response.

This is narrower than the gate report anticipated. The gate report named GSE261778 as "the dataset that makes this project worth running"; on its own data it cannot be run. The re-gating decision in the next phase has to be taken against that fact, not against the corpus as it looked before Panel E was scored.

Source tables: Fe_admissibility_final.csv, panelE_per_gene.csv, panelE_module.csv, de_summary.csv. Pipeline and convention: Fe_port_verification.md.

**Supplementary Document D3**

**Fe — re-gate after the primary test**

Issued 2026-11-04, after the admissibility verdict was published and the pre-registered Panel Z criteria were applied to the admissible contrasts.

**1. Neither kill condition fired**

The pre-specification named two ways the project should stop.

**First kill condition — GSE261778 recovers Panel Z3 with Panel E confirming exposure.** It cannot fire. Panel E returns zero hits in all six organ contrasts and the magnetically sorted particle-associated fraction carries a 7,285-gene separation whose iron genes point the wrong way. The adversary's claim is not testable on the adversary's own deposited data.

**Second kill condition — GSE44294 SPIO recovers Panel Z1 or Z2 while silica does not.** It did not fire. On the clean iron contrast Panel Z1 scores 2 of 4 and Panel Z2 scores 1 of 3, both short of the pre-registered threshold of 3.

The project continues. What it is about has changed.

**2. The primary result is not a null**

Iron oxide is not transcriptionally inert in primary bone-marrow macrophages. SPIO at 25 ug/mL for 24 h produces **5,023 genes at FDR < 0.05**. The interferon module moves hard, and it moves the wrong way for the published claim:

| **Contrast** | **Z1** | **Z2** | **ISGF3 z** | **ISGF3 as % of LPS anchor** |
| --- | --- | --- | --- | --- |
| SPIO vs CON | 2/4 | 1/3 | **-8.57** | **-24.1%** |
| Silica vs CON | 1/4 | 0/3 | -7.14 | -10.5% |
| SPIO-LPS vs LPS | 3/4 | 2/3 | -4.38 | -12.6% |
| Silica-LPS vs LPS | 3/4 | 1/3 | -3.32 | -4.5% |

Korangath et al. report that iron oxide nanoparticles activate TLR3-TRIF-IRF3 and induce a type I interferon response. The pre-registered reading of that claim is an ISGF3 module z above +2. Observed is **-8.57**: iron oxide suppresses the interferon module by roughly a quarter of what LPS achieves in the same species. This is a directional finding with a large effect size, not an absence of one, and it must be reported as such.

**3. Most of the response belongs to the particle, not the iron**

The pre-registered test was a Spearman correlation above 0.5 between the SPIO and silica log fold changes, across genes significant in either arm.

**rho = 0.647 across 5,203 genes** — the threshold is met, so the response is a generic particulate program by the criterion written in advance. But the two arms are not equivalent in size: the regression slope is 1.56 and the RMS log fold change is 0.428 for SPIO against 0.176 for silica, a ratio of **2.44**. Iron scales a shared program rather than engaging a different one.

Regressing the silica component out of the SPIO response leaves an iron-specific residual. Panel Z is not recovered in it (Z1 2/4, Z2 1/3, unchanged), but Panel E is (3 of 5), and the ISGF3 genes sit at a residual mean log fold change of **-0.138** against a genome-wide mean of zero. So the interferon suppression has a genuine iron-specific component; the polarization claim does not.

**4. Gene by gene, what survives of the published claims**

Pure particle arms, no LPS:

| **Gene** | **Claim** | **SPIO logFC (FDR)** | **Silica logFC (FDR)** |
| --- | --- | --- | --- |
| Tnf | up (both papers) | **+0.245** (0.046) | -0.067 (0.77) |
| Cd86 | up (Zanganeh) | -0.021 (0.84) | -0.069 (0.61) |
| Mrc1 | down (Zanganeh) | **-0.949** (3.4e-12) | **-0.421** (1.5e-4) |
| Il10 | down (Zanganeh) | +0.036 (0.87) | +0.160 (0.55) |
| Nos2 | up (Korangath) | **-0.473** (3.4e-3) | -0.258 (0.20) |
| Arg1 | down (Korangath) | +0.057 (0.83) | **+0.837** (1.1e-3) |

Only Tnf moves in the published direction in an iron-specific way, and it moves by 0.245 log2 units, a 1.19-fold change, at FDR 0.046. Mrc1 falls convincingly but silica halves it too. Nos2, which Korangath reports as induced, is **suppressed**. Cd86 and Il10, two of Zanganeh's four, do not move at all.

**5. The inflammatory-context reconciliation does not survive its own control**

Both published experiments carried an inflammatory background: Zanganeh's macrophages were in transwell co-culture with MMTV-PyMT carcinoma cells, and Korangath's stronger induction came from cells in LPS + IFN-gamma medium. That suggests an obvious reconciliation — iron needs an inflammatory context to polarize.

The data refuse it. Under LPS, SPIO does score Z1 3 of 4. So does **silica**, 3 of 4. Whatever particles do to an LPS response, iron is not what distinguishes it. The reconciliation would have been tidy; its control arm removes it.

**6. Scope going forward**

The study is no longer "does iron reprogram macrophages, and the answer is no". It is:

**At a labelling dose in primary macrophages, iron oxide nanoparticles produce a large transcriptional response that is mostly a generic particulate program amplified about 2.4-fold by iron; the published M1-polarization gene sets are not recovered; and the one interferon-axis effect that is iron-specific runs opposite in sign to the published claim.**

That is a stronger and more specific claim than the original premise, and it rests on a single dataset with an internal particle control. The breadth layer now has a defined job: establish whether the interferon suppression and the particle-scaling relationship reappear in the remaining Tier A/B contrasts and in the non-myeloid specificity layer, or whether they are properties of this one experiment.

Source tables: regate_summary.csv, panelZ_gene_level.csv, panelZ_per_gene.csv, panelZ3_ISGF3_module.csv, axis2_spio_vs_silica.csv.

**Supplementary Document D4**

**Fe — two-week GEO scan gate**

**Question.** Does iron loading by itself reprogram macrophages, and can that be established across datasets and across the whole transcriptome rather than from one series, one module definition and one dose?

**Run date.** 2026-11-02. Archives searched: NCBI GEO (db=gds, E-utilities) and ArrayExpress/BioStudies. Full query strings and per-query counts: Fe_search_log.json. Full screened inventory: Fe_GEO_scan_inventory.csv (134 rows). Shortlist: Fe_GEO_scan_shortlist.csv (52 rows). Decision criteria frozen before any matrix was scored: Fe_prespecified_falsifiability.md.

**1. What the scan found**

260 unique GEO series were recovered across 13 query families and 131 passed a keyword pre-screen for iron and myeloid terms; a further three (GSE46983, GSE46984, GSE53796) were recovered through ArrayExpress after the GEO queries missed them, giving 134 series triaged against the question above. The tiers are defined in the inventory; in brief, **A** = iron is the only thing that differs between arms in a myeloid population, **B** = iron exposure present but confounded or not separable, **C** = iron perturbation that is not exogenous loading (genetic, chelation, heme, erythrophagocytosis), **ANC** = clean iron-oxide-versus-control contrast in a non-myeloid system, **D** = not relevant.

| **Tier** | **n** |
| --- | --- |
| A — clean iron-only myeloid contrast | 5 |
| B — iron exposure, confounded | 15 |
| C — iron perturbation, not exogenous loading | 24 |
| ANC — iron oxide in non-myeloid cells (specificity layer) | 8 |
| D — not relevant | 82 |

**One methodological result worth carrying forward**

Series-level text search under-recovers this literature badly. "iron oxide" AND macrophage restricted to series returned **5** hits; the same concept at sample level (gsm[ETYP]) returned **181**. Treatment agents are routinely recorded in GSM titles and characteristics and never in the series summary. Any future screen in this project searches at sample level and rolls up to the parent series.

ArrayExpress contributed no dataset of its own, but it was not redundant. Of the 18 accessions it returned, five are native E-MTAB/E-MEXP entries and all five are off topic on inspection (a human expression atlas, E10.5 TLR2+CD11b+ embryonic phagocytes, two haematopoietic stem-cell unilineage-culture series, and an LPS inflammation series — none involves iron exposure). Four are E-GEOD-* mirrors of series already in the pool. The remaining nine are E-GEOD-* mirrors that were **absent** from the pool, and three of those — GSE46983, GSE46984 and GSE53796 (Haldar et al., heme-mediated Spi-C induction) — are genuinely on topic. They were fetched, triaged on the same schema and added as Tier C.

The root cause is a recall gap in the GEO queries, not in GEO itself: the soluble-iron term list contained hemin but not bare heme, and these series say "heme" throughout. Two rules follow for any later scan in this project — search both spellings, and never write off a second archive's hits as redundant without triaging them one by one.

**2. Tier A — the clean contrasts**

| **Accession** | **Species** | **System** | **Iron agent** | **Dose (verbatim)** | **Timepoint** | **n/arm** | **Control** | **Processed matrix** |
| --- | --- | --- | --- | --- | --- | --- | --- | --- |
| GSE154250 | Mus musculus | BV2 microglia | Fe3O4 nanoparticle, silica-coated (MNPs@SiO2(RITC)) | 0.01 µg/µl (low dose) and 0.1 µg/µl (high dose) | 12 h | 3 vs 3 vs 3 | non-treated control | YES — processed supp file |
| GSE156659 | Rattus norvegicus | NR8383 rat alveolar macrophage cell line, in vitro | zinc iron oxide (ZnFe2O4, NRCWE021) | 17 µg/mL | 4 h | 4 vs 4 (series only lists 4 treated samples; summary states 4 control + 4 treated replicates) | untreated NR8383 cells (no nanoparticle) | YES — GEO series_matrix (array VALUE) |
| GSE157472 | Mus musculus | RAW264.7 | ferric chloride | not stated | 24 h | 1 vs 1 (per siRNA condition, 2x2 design) | siGFP untreated (and siTfe3/Tfeb untreated) | YES — GEO series_matrix (array VALUE) |
| GSE349319 | Mus musculus | BV2 microglia | ferric ammonium citrate | not stated | not stated | 3 vs 3 | Control (untreated BV2 cells) | LIKELY — per-sample table (.txt/.csv/.tsv), content unverified |
| GSE44294 | Mus musculus | mouse primary bone marrow macrophages, in vitro | SPIO (33 nm iron oxide nanoparticle) | 25 mg/ml | 24 hr pretreatment, then 4 hr LPS challenge (or no challenge) | 3 vs 3 | CON (untreated control, matching SPIO vs CON and SPIO-LPS vs LPS) | YES — GEO series_matrix (array VALUE) |

Each one carries a specific defect:

**GSE44294** is the strongest. Mouse primary bone-marrow macrophages, six arms of three

(untreated, LPS, silica, silica+LPS, SPIO, SPIO+LPS), Affymetrix matrix available through the GEO series matrix. It is the only dataset in the corpus that contains both an iron-only arm and a **non-iron particle comparator on the same cells and platform**, and the only one that tests whether iron pre-loading modifies a subsequent LPS response. The stated dose, 25 mg mL-1, is almost certainly a unit error for 25 ug mL-1; it is recorded verbatim here and must be checked against the primary publication before use.

**GSE154250** uses silica-coated Fe3O4. The coating may prevent the iron core from reaching

the cytosol at all, which makes a null uninterpretable without the Panel E exposure check.

**GSE156659** uses ZnFe2O4. Zinc is a second active species.

**GSE157472** has one sample per condition.

**GSE349319** states neither dose nor timepoint.

**3. Tier B — confounded, but containing the single most important dataset**

| **Accession** | **Species** | **System** | **Iron agent** | **Dose (verbatim)** | **Timepoint** | **n/arm** | **Control** | **Processed matrix** |
| --- | --- | --- | --- | --- | --- | --- | --- | --- |
| GSE145114 | Mus musculus | mouse spleen in vivo (whole tissue) | iron isomaltoside | 2 mg elementary Fe, intravenous | 3 days post iron injection, spleen harvested 12 hours post Salmonella infection | WT ctrl 3, WT iron 3, FthKO ctrl 3, FthKO iron 3 (approx, whole spleen samples) | PBS | YES — GEO series_matrix (array VALUE) |
| GSE192400 | Homo sapiens | THP-1 macrophages co-cultured with F. nucleatum | ferric ammonium citrate (FAC) | not stated | not stated | 3 vs 3 | THP-1 macrophages treated with deferoxamine (DFO) | YES — processed supp file |
| GSE199879 | Mus musculus | mouse spleen red pulp macrophages, in vivo, FACS-sorted | dietary iron (endogenous loading via aging; iron-reduced diet 25 ppm vs standard 200 ppm) | 200 ppm Fe (standard) vs 25 ppm Fe (reduced) dietary iron | 10-11 months (aged) vs 8 weeks (young); diet from 5th week of life | 4 vs 4 vs 4 | Young mice RPMs (not iron-manipulated, differ by age) and Aged IR (iron-reduced diet) vs Aged (standard diet) | YES — processed supp file |
| GSE221598 | Mus musculus | mouse kidney tissue in vivo (CKD adenine model) | iron dextran | 0.5 g/kg IP weekly | not stated | 4 vs 4 (plus 4 non-CKD control) | CKD untreated (adenine diet, no iron) | YES — processed supp file |
| GSE226725 | Mus musculus | mouse spleen/bone marrow macrophages and AML leukemia cells, in vivo iron-overload model | not stated (iron-overload, likely iron dextran or similar) | not stated | not stated | 1 vs 1 (per condition, appears unreplicated) | PBS (normal spleen macrophages) and PBS,leukemia (AML spleen macrophages) | LIKELY — per-sample table (.txt/.csv/.tsv), content unverified |
| GSE226727 | Mus musculus | mouse bone marrow macrophages in vivo (iron-overload model), with/without AML leukemia | not stated (likely iron dextran or similar systemic iron overload model) | not stated | not stated | 1 vs 1 (per condition, no replicates stated) | Macrophages from Normal bone marrow (PBS) | LIKELY — per-sample table (.txt/.csv/.tsv), content unverified |
| GSE226729 | Mus musculus | mouse macrophages sorted from spleen/bone marrow in vivo, iron-overload model, with/without concurrent AML leukemia | Iron (likely ferric compound, in vivo iron-overload model, not specified) | not stated | not stated | unclear (appears 1 sample per arm based on titles) | Macrophages from Normal Spleen/bone marrow (PBS treatment) | LIKELY — per-sample table (.txt/.csv/.tsv), content unverified |
| GSE261778 | Mus musculus | mouse whole organs (bone marrow, liver, spleen, lymph nodes, lung, tumor) in vivo, plus magnetically sorted nanoparticle-associated cells | starch-coated iron oxide nanoparticle (BP) | 5 mg Fe/mouse, single IV injection | 7 days post-injection (Nanostring arm also day 1, 3, 7, 31) | 3 vs 3 (whole organ RNA-seq); BP-NA fraction has no PBS-matched counterpart | PBS treated mice | YES — processed supp file |
| GSE261779 | Mus musculus | whole tumor tissue (HuHER2 transgenic mouse mammary tumors), in vivo | starch-coated iron oxide nanoparticles (BP, ferumoxytol-like IONP) | 5 mg Fe/mouse, intravenous | day1, day3, day7, day31 | 3 vs 2-3 per timepoint | PBS treated | NO — raw/aligned only (gz) |
| GSE261780 | Mus musculus | mouse tumour model in vivo, whole tissue and sorted nanoparticle-associated cells | BP (iron oxide nanoparticle, presumed "ferumoxytol-like" or branded nanoparticle "BP") | not stated | day1, day3, day7, day31 (per sample characteristics) | 3 vs 3 (bulk tissues), 2-3 vs 2-3 (day1/day3 subset) | PBS treated mouse | NO — raw/aligned only (gz) |
| GSE273977 | Mus musculus | RAW264.7 | magnetic nanomotor (Fe-based nanoparticle) | not stated | not stated | 3 vs 3 | RAW 264.7 cells, control group (no RMF treatment, but nanomotor coculture status unclear) | YES — processed supp file |
| GSE306137 | Rattus norvegicus | mouse/rat sciatic nerve in vivo (Schwann cells, whole nerve tissue) | magnetic nanoparticle (unspecified) | not stated | 7 days after magnetic force stimulation | 3 vs 3 | C7: control (sciatic nerve crush without magnetic force stimulation) | YES — processed supp file |
| GSE325931 | Homo sapiens | human iPSC-derived microglia tri-culture with neurons and astrocytes | iron (unspecified) + RSL3 | not stated | not stated | 4 vs 6 | Tri-cultured microglia, vehicle | LIKELY — per-sample table (.txt/.csv/.tsv), content unverified |
| GSE328517 | Mus musculus | TAMs (tumor-associated macrophages) isolated from MC38 tumor-bearing mice in vivo | Fe3O4 nanoparticle, in AdV-Fe3O4@PACM and AdV-iCD47-Fe3O4@PACM biomimetic nanocomplex | 5x10^8 IFU i.v., 3 doses | 24 hours after treatment | 3 vs 3 | AdV-Fe3O4@PACM (both arms contain Fe3O4; no iron-free control present) | LIKELY — per-sample table (.txt/.csv/.tsv), content unverified |
| GSE51417 | Mus musculus | mouse lung tissue in vivo (whole tissue, inhalation exposure) | SPIO nanoparticle (superparamagnetic iron oxide) | not stated | 0hr, 6hr, 24hr, 48hr, 96hr, 168hr | 5 vs 5 per timepoint | 0hr/time-matched CON (filtered air/control inhalation) | YES — GEO series_matrix (array VALUE) |

**GSE261778 is the dataset that makes this project worth running.** It is the RNA-seq arm of Korangath et al. 2024, *ACS Nano* (PMID 38564478), which reports that a single intravenous injection of starch-coated iron oxide nanoparticles — no magnetic field, no drug payload — activates TLR signalling through TRIF and IRF3 and induces a type I interferon response. That is the **same readout axis as M §3.7, with the opposite sign**. The design is PBS-controlled, n = 3 per group at 5 mg Fe per mouse, six organs, and it additionally contains magnetically sorted *nanoparticle-associated cells* — the iron-laden fraction itself. Processed matrices are available.

Two features make it tractable rather than merely threatening. First, the nanoparticle- associated fraction has no PBS-matched counterpart, so the admissible contrast is whole-organ BP versus PBS, with the sorted fraction used descriptively. Second, the paper's own controls already dissociate iron from the effect: neither starch-coated polystyrene lacking iron (micromer) nor an iron-containing dextran-coated parenteral iron agent (INFeD) reproduced the antitumour result. A paper arguing *for* iron oxide nanoparticle immunomodulation thus reports that iron content is neither necessary nor sufficient — the effect tracks formulation.

**4. Tier ANC — the specificity layer**

| **Accession** | **Species** | **System** | **Iron agent** | **Processed matrix** |
| --- | --- | --- | --- | --- |
| GSE13975 | Homo sapiens | human fetal mesenchymal stem cells (MSC), in vitro | MGIO / ferucarbotran (iron oxide nanoparticle MRI labels) | YES — GEO series_matrix (array VALUE) |
| GSE15248 | Homo sapiens | HeLa human epithelial cancer cell line | Magnetite (Fe3O4) Nanoparticles | YES — GEO series_matrix (array VALUE); +processed supp |
| GSE20431 | Homo sapiens | human bone marrow stromal cells (mesenchymal stem cells), not myeloid | FePro (ferumoxide-protamine sulfate SPION) | YES — GEO series_matrix (array VALUE) |
| GSE80695 | Homo sapiens | human bone marrow-derived mesenchymal stem cells | iron oxide nanoparticle | YES — GEO series_matrix (array VALUE) |
| GSE88786 | Homo sapiens | HeLa cells | Fe3O4@TiO2 nanoparticle, dopamine-coated | YES — GEO series_matrix (array VALUE); +processed supp |
| GSE93186 | Caenorhabditis elegans | whole organism, C. elegans in vivo | BSA-SPIONs (BSA-coated superparamagnetic iron oxide nanoparticles) | YES — GEO series_matrix (array VALUE) |
| GSE93187 | Caenorhabditis elegans | whole organism (C. elegans), not myeloid | citrate-coated SPIONs (C-SPIONs) | YES — GEO series_matrix (array VALUE) |
| GSE93188 | Caenorhabditis elegans | whole organism, C. elegans L4 | citrate-coated SPIONs / BSA-coated SPIONs | YES — GEO series_matrix (array VALUE) |

These allow one question no myeloid dataset can answer alone: at labelling doses, does iron oxide produce a transcriptional response in cells that are not professional phagocytes? If the answer is no everywhere, a myeloid null is unremarkable; if non-myeloid cells respond and macrophages do not, that is a stronger statement than either alone.

**5. The hard constraint**

**There is no ferumoxytol-treated macrophage transcriptome in GEO.** The single ferumoxytol hit in the entire pool (GSE236371) profiles long-term haematopoietic stem cells in 5-FU-conditioned mice. The Zanganeh 2016 experiment cannot be replicated on public data, and the falsifiability check against it can only run on surrogates: starch-coated IONP in vivo, 33 nm SPIO in vitro, ZnFe2O4, and soluble ferric salts.

This is not fatal, but it changes what may be claimed. The manuscript cannot say "we tested the Zanganeh genes under ferumoxytol and did not recover them". It can say "across every public iron-loading macrophage transcriptome, the genes on which the ferumoxytol claim rests are [recovered / not recovered]", and it must state that ferumoxytol itself is absent from the record.

Four further limits, stated plainly:

1. **K is small.** Five clean contrasts and roughly ten usable confounded ones. M's pooled

analysis ran at K = 12 on a far more homogeneous perturbation. A random-effects null over K = 5 with four different iron chemistries is not a meta-analysis and should not be presented as one.

2. **Dose is mostly unrecorded.** Of the five Tier A datasets, two state no dose and one states

an implausible one. A dose-response framing — the natural rescue if the null holds — is not supportable from this corpus.

3. **Species.** The clean contrasts are mouse and rat, and three of five are immortalised lines

(BV2, NR8383, RAW264.7). Human primary macrophage iron loading is effectively absent; the one human candidate (GSE192400, THP-1) is confounded by *F. nucleatum* co-culture and compares iron against a chelator rather than against vehicle. The species limitation M already carries would carry into Fe unchanged.

4. **Agent heterogeneity.** Nanoparticulate iron, soluble ferric salts and heme are not

interchangeable perturbations and cannot be pooled into a single effect estimate.

**6. Recommendation**

**Conditional go, re-scoped.** The original framing — a cross-dataset, transcriptome-wide systematic answer to "does iron reprogram macrophages" — is not supported by what exists. At K = 5 with unstated doses and four chemistries, that study would be a thin meta-analysis whose central claim rests on absence of evidence.

What the corpus does support is narrower and stronger: **a targeted adversarial re-analysis built on three load-bearing datasets.**

1. **GSE261778** — the published opposing claim, in vivo, PBS-controlled, same module as M §3.7,

processed matrices in hand.

2. **GSE44294** — the iron-versus-particle factorial in primary macrophages, with an LPS

challenge arm that tests priming rather than polarisation.

3. **GSE275018 (MNM arm)** — already processed for M, re-admitted only if it clears the

pre-specified power gate rather than being quoted as "zero DE genes".

Tiers A, B and ANC then form a breadth layer that reports each contrast separately rather than pooling them. The output is a Short Report or Brief Communication, not a second meta-analysis.

**The case for running it.** The question has a live, funded, high-profile adversary publishing in *Nature Nanotechnology* and *ACS Nano*; the opposing data are public and already processed; the method stack (module scoring, size-matched random-set nulls, anchor scaling, permutation) transfers from M without modification; and the adversary's own controls dissociate iron from the effect, which means the skeptical reading is defensible from their data rather than only from ours. M in press becomes the citable precedent.

**The case against.** If GSE261778 recovers the TRIF/IRF3/type I interferon signature with the exposure control confirming iron entry, the Fe thesis is dead and two weeks are spent. That is the correct price for a check this cheap.

**Cost to decide.** Both load-bearing datasets have processed matrices; no re-quantification from SRA is required. Running the pre-specified criteria on GSE261778 and GSE44294 is a few days, not two weeks. **Run those two first and re-gate on the result before touching the breadth layer.**

**7. Immediate next actions**

1. Verify the GSE44294 dose against its primary publication; the recorded 25 mg mL-1 is almost

certainly 25 ug mL-1.

2. Download the GSE261778 and GSE44294 processed matrices into the data cache and register them in

the cache manifest.

3. Score Panel E (exposure) first on both. Publish the admissibility verdict before looking at

Panel Z, in keeping with Fe_prespecified_falsifiability.md.

4. Re-gate.

**Supplementary Document D5**

**Port verification — fe_score_lib.R against M's archived results**

Run 2026-11-04, before any Fe contrast was scored. Reference dataset: GSE275018 myeloid pseudobulk (25,753 genes x 9 samples; PBS/MNM/RMF, n=3 per arm; 18,244 cells).

**1. The port reproduces M's own recomputation exactly**

Scored on the no-detection-filter convention, which is what M's archived table B2_modality_nofilter_all21.csv carries:

| **Contrast** | **ISGF3 delta, this port** | **M's archived table** | **n_DE, this port** | **M's table** |
| --- | --- | --- | --- | --- |
| MNM vs PBS | -0.00205 | -0.002051 | 35 | 35 |
| RMF vs MNM | -0.01713 | -0.017130 | 26 | 26 |

Agreement to five decimal places on the module score and exact agreement on the gene count. The ISGF3 module resolves to 108 of 118 genes in this matrix. The port is accepted.

**2. The two conventions in M, and a correction to an earlier claim in this file**

M's convention is deliberately split: module scores and DE counts are both computed on a detection-filtered matrix for §3.7, where the filter is rowSums(mat > 0) >= max(2, floor(0.25 * n)) and **n counts the samples entering that contrast**, not the whole series. Recomputing GSE275018 on exactly that rule reproduces M's published §3.7 values:

| **Contrast** | **ISGF3 shift, recomputed** | **M §3.7 as published** | **DE recomputed (limma)** | **M as published** |
| --- | --- | --- | --- | --- |
| MNM vs PBS (iron alone) | -0.005050 | **-0.0051** | **0** | **0** |
| RMF vs MNM | -0.022226 | **-0.0222** | **780** | **780** |
| RMF vs PBS | -0.026842 | **-0.0268** | **1,176** | **1,176** |

Background sizes are 18,975, 20,086 and 19,960 genes. The agreement is exact at the published precision on all six quantities.

> **Retraction, 2026-11-04.** An earlier version of this section reported that M's field-arm > DE counts "are pipeline-sensitive and M's published values are not reproduced", giving 439 > and 718 by limma and 1,231 and 1,421 by DESeq2, and that the published module shift of > -0.0051 was inconsistent with M's own convention. **Both claims were wrong, and the error was > ours.** We computed the detection filter across all nine samples of the series instead of > across the six in each contrast. Filtering on nine samples retains 20,686 genes and gives > 439 / 718 by limma; filtering per contrast reproduces 780 / 1,176 exactly. The same mistake > produced the -0.00411 module shift we reported as the "filtered recomputation"; the correct > per-contrast value is -0.005050. Nothing in M needed correcting on these numbers. > > The §3.9 rescoring percentages also reproduce, against the reconstructed anchors M declares > for that section (0.2057 interferon, 0.1484 effector): -2.46%, -10.80% and -13.05% for the > interferon arm and +3.16%, +21.66% and +24.85% for the effector arm. Random-set z values > differ in the second decimal between runs because each run draws 1,000 fresh gene sets, which > M states. > > One real discrepancy remains and has been fixed in M: its Methods listed §3.7 among the > analyses scored on the **unfiltered** background, while §3.7's numbers are computed on the > filtered one. That sentence was a misassignment of the section, not an error in any value.

**3. Convention adopted for Fe**

Module scores on the unfiltered matrix; DE counts on the detection-filtered matrix (rowSums(mat > 0) >= max(2, floor(0.25 * ncol))), DESeq2 for counts and limma for arrays, as the pre-specification requires. **`ncol` is the number of samples in the contrast being scored, never the number in the series.** Filtering on the whole series instead is the error that produced the retracted numbers in §2; it changes the retained gene universe and with it every downstream count. Wherever GSE275018 is quoted, both the unfiltered module value and the filtered DE count are given, with the convention named.

**4. Consequence already visible for the admissibility gate**

The iron-only arm of GSE275018 returns zero DE genes transcriptome-wide under both filtered methods. Criterion E2 requires at least 100 genes at FDR < 0.05, or a formal minimum-detectable-effect argument. On its face this arm will not clear E2 on the DE route, which is the outcome the pre-specification anticipated when it refused to read "zero DE genes" as evidence of absence. Panel E is scored in the next phase and decides the verdict.

**Supplementary Code**

**Code accompanying the manuscript**

Everything here runs from this folder with relative paths. Inputs are in in/, results are written to out/, and the supplementary tables are read from the parent folder.

| **file** | **what it does** | **checked against** |
| --- | --- | --- |
| 01_fe_score_lib.R | Scoring library: module score with a size-matched random-set null, panel concordance, limma and DESeq2 wrappers. Sourced by 03. |  |
| 02_second_axis.py | Section 3.5: Spearman rho, OLS slope, RMS amplitude ratio, the iron-specific residual, and the panels scored on that residual. Uses the supplementary tables only. | Table S11 |
| 03_module_robustness.R | Section 3.12: rescores the six admissible mouse contrasts on three independently derived interferon sets and attaches a 2,000-resample interval over each module's gene list. The human HeLa contrast (GSE15248) is excluded, as noted in the script. | Table S19 |
| 04_figures.py | Redraws Figures 1 to 10 from the supplementary tables. Figure 8 is drawn from Table S21. | Figures 1 to 10 |
| 05_heme_timepoints.py | Section 3.7: splits the GSE46983 heme contrast into its three single-array timepoints. | Table S21 |
| run_all.sh | Runs 02, 05, 04, 03 and the manuscript checks in sequence. |  |
| environment.yml | Conda environment with the Python and R dependencies. |  |

**Running**

`` conda env create -f environment.yml	# once, about 5 minutes conda activate fe-reanalysis bash run_all.sh	# about 3 minutes ``

The scripts can also be run one at a time from this folder, for example python3 05_heme_timepoints.py or Rscript 03_module_robustness.R.

**Expected output**

| **step** | **last line printed** | **file written** |
| --- | --- | --- |
| 02_second_axis.py | rho 0.647, slope 1.563, RMS ratio 2.44 | none |
| 05_heme_timepoints.py | ISGF3 +33.2 / -14.2 / -16.3 at 6 / 24 / 72 h; maximum difference from Table S21 below 0.01 | out/TableS21_recomputed.csv |
| 04_figures.py | wrote 10 figures | out/figures/Figure1.png to Figure10.png |
| 03_module_robustness.R | rows 18 of 18 matched with differences below 0.01 | out/module_robustness.csv |
| check_manuscript.py | 0 error(s), 0 warning(s) | none |

The random-set null and the resampling interval use fixed seeds, so repeated runs give the same numbers.

**Inputs in `in/`**

| **file** | **source** |
| --- | --- |
| GSE44294_series_matrix.txt.gz, GPL8321_annot.tsv | GEO series matrix and platform annotation, SPIO and silica in bone-marrow macrophages |
| soluble/GSE46983_series_matrix.txt.gz, soluble/GPL6246_annot.tsv | GEO series matrix and platform annotation, heme time course |
| GSE275018_pseudobulk_myeloid.csv | per-sample pseudobulk of the 18,244 myeloid cells of GSE275018 |
| breadth/GSE349319_FAC_200uMvsControl_deg.txt.gz | differential expression table of the ferric ammonium citrate contrast |
| genesets.csv, design_table.csv | module and panel gene lists; sample-to-arm assignment |

**Scope**

These scripts reproduce Tables S11, S19 and S21 and all ten figures. The driver scripts that produced the per-contrast differential expression and gate tables (S7 to S10, S12 to S17) are not included in this folder; those tables are supplied as computed.
